# Activation and desensitization of the nociceptive Pickpocket channel by wound signal and velvet-ant toxin

**DOI:** 10.64898/2026.12.14.773888

**Authors:** Didi Xu, Qiqi Jiang, Jingpeng Ge

## Abstract

Rapid detection of tissue damage and noxious stimuli is essential for animal survival. In *Drosophila*, Pickpocket 1 and Pickpocket 26 (PPK1/PPK26) form a heteromeric DEG/ENaC channel involved in locomotion and mechanical nociception. It responds to the wound-released peptide Vulnusin and the velvet-ant venom toxin Do6a, but its gating kinetics and activation mechanisms remain unclear. Here, we showed that Vulnusin evokes rapidly desensitizing currents, while Do6a elicits sustained, slow desensitizing currents. Cryo-EM structures reveal a 1:2 PPK1/PPK26 heterotrimer in apo, Vulnusin-bound and Do6a-bound conformations. Both peptides occupy the same pocket at only one of the three non-equivalent subunit interfaces. The Vulnusin-bound structure reveals greater pocket contraction and more extensive asymmetric structural rearrangements across the channel than the Do6a-bound structure. We further show that replacing Do6a I6′ with leucine switches slow to fast desensitization. These findings define peptide recognition and channel activation in a DEG/ENaC channel mediating injury- and venom-associated nociception.

## Introduction

Nociceptive pain begins with the detection of potentially damaging mechanical, thermal or chemical stimuli by specialized sensory neurons called nociceptors^1–3^. Mechanical injury can engage these neurons not only through direct force sensing, but also through chemical signals released from the surrounding tissue during tissue damage and inflammation^4^. These chemicals can activate sensory ion channels directly or act through other receptors to increase neuronal responsiveness, contributing to the initiation and amplification of pain^5,6^. Although this chemical route to nociception is well established, the molecular mechanisms linking injury-associated signals to sensory ion-channel activation remain incompletely understood. In *Drosophila*, the epidermal peptide Vulnusin acts as a wound signal that activates the Pickpocket 1/Pickpocket 26 (PPK1/PPK26) channel in nociceptive neurons and triggers protective rolling^7^, providing a model for understanding how mechanical injury is sensed by ion channels.

PPK1 and PPK26 belong to the degenerin/epithelial sodium channel (DEG/ENaC) family, which has 31 members in *Drosophila* and also includes mammalian epithelial sodium channels (ENaCs) and acid-sensing ion channels (ASICs). While mammalian ENaCs and ASICs mediate epithelial sodium transport, extracellular acidification sensation and neuronal signaling^8,9^, the invertebrate DEG/ENaCs play critical roles in touch^10^, proprioception^11^, locomotion^12^, water and salt sensing^13,14^, pheromone sensing^15^, nociception^16,17^, and neuropeptide signaling^18^. Early genetic studies established the functional roles of PPK1 in larval locomotion and mechanical nociception, with subsequent work identifying PPK26 as its interacting partner^12,16,17,19^. Both subunits are coexpressed in class IV dendritic arborization (C4da) nociceptive neurons, which respond more strongly to fine rather than to broad mechanical probes at the same applied force, consistent with detecting localized, potentially damaging stimuli^20^. This nociceptive pathway is also targeted by the velvet-ant venom toxin Do6a, which activates these neurons through PPK1/PPK26^21^. Despite their different origins, Vulnusin (LSPGALKSAA-NH₂) and Do6a (LSPAVIASLVG-NH₂) share an N-terminal L1’-S2’-P3’ sequence and C-terminal amidation^7,21^. However, the electrophysiological properties of the two peptide-evoked responses have not been directly compared, and the molecular mechanisms underlying peptide recognition, channel activation and gating kinetics remain largely unknown.

DEG/ENaC channels share a common trimeric architecture, but use different extracellular sites and mechanisms for activation^22–25^. For example, ASICs sense protons through several regions, including the acidic pocket^26^. FaNaCs, the neuropeptide-gated DEG/ENaC from *Aplysia californica* and *Malacoceros fuliginosus*, bind FMRFamide in a pocket near the top of the channel^24,25^. ENaCs are activated by proteolytic cleavage^22,27^. This diversity makes the peptide-binding site of PPK1/PPK26 difficult to predict and complicates the use of related channels as templates for drug design. In addition, PPK1/PPK26 contains two different subunit types, whose non-equivalent interfaces may contribute unequally to peptide recognition and gating. Direct structural and functional analysis is therefore needed to establish where peptides bind and how these distinct interfaces couple binding to channel activation, with potential implications for ligand design across the DEG/ENaC family.

Here, we combined cryo-electron microscopy (cryo-EM) and electrophysiology to investigate the molecular mechanisms underlying PPK1/PPK26 assembly, peptide recognition and gating. The apo and peptide-bound structures reveal one PPK1 and two PPK26 subunits, with peptide binding observed only at the PPK26b-PPK1 interface. Vulnusin evokes rapidly desensitizing currents and is associated with greater pocket contraction and asymmetric rearrangements extending towards the pore. Do6a is less potent but produces sustained, slowly desensitizing currents, while its bound structure remains closer to the apo conformation. Surprisingly substituting a single Do6a I6’ residue with leucine converts this sustained response to rapid desensitization. Together, these structural and functional comparisons elucidate PPK1/PPK26 assembly, ligand recognition and desensitization mechanisms, and show that a single residue difference between two related peptides can tune desensitization kinetics.

## Results

### Sustained activation by Do6a and overall structure of PPK1/PPK26

Previous studies showed that Vulnusin and Do6a activate *Drosophila* larval C4da nociceptive neurons through PPK1/PPK26^7,21^. Vulnusin-evoked currents were also recorded in S2 cells expressing both subunits during peptide perfusion, but activation or desensitization kinetics were not characterized^7^. We therefore combined whole-cell recording with rapid solution exchange in Sf9 cells coexpressing PPK1 and PPK26 to compare the two peptide-evoked responses directly (Fig. 1a, Extended Data Fig.1a,b). Neither peptide evoked detectable currents when either subunit was expressed alone. We found that Vulnusin activated the channel complex with an EC₅₀ of 0.53 ± 0.17 μM and evoked currents that desensitized rapidly during peptide application (τ_des = 318.41 ± 26.31 ms, measured at 10 μM Vulnusin). In contrast, Do6a was approximately tenfold less potent (EC₅₀ = 5.20 ± 1.63 μM), but evoked sustained currents that desensitized much more slowly.

**Figure 1.**
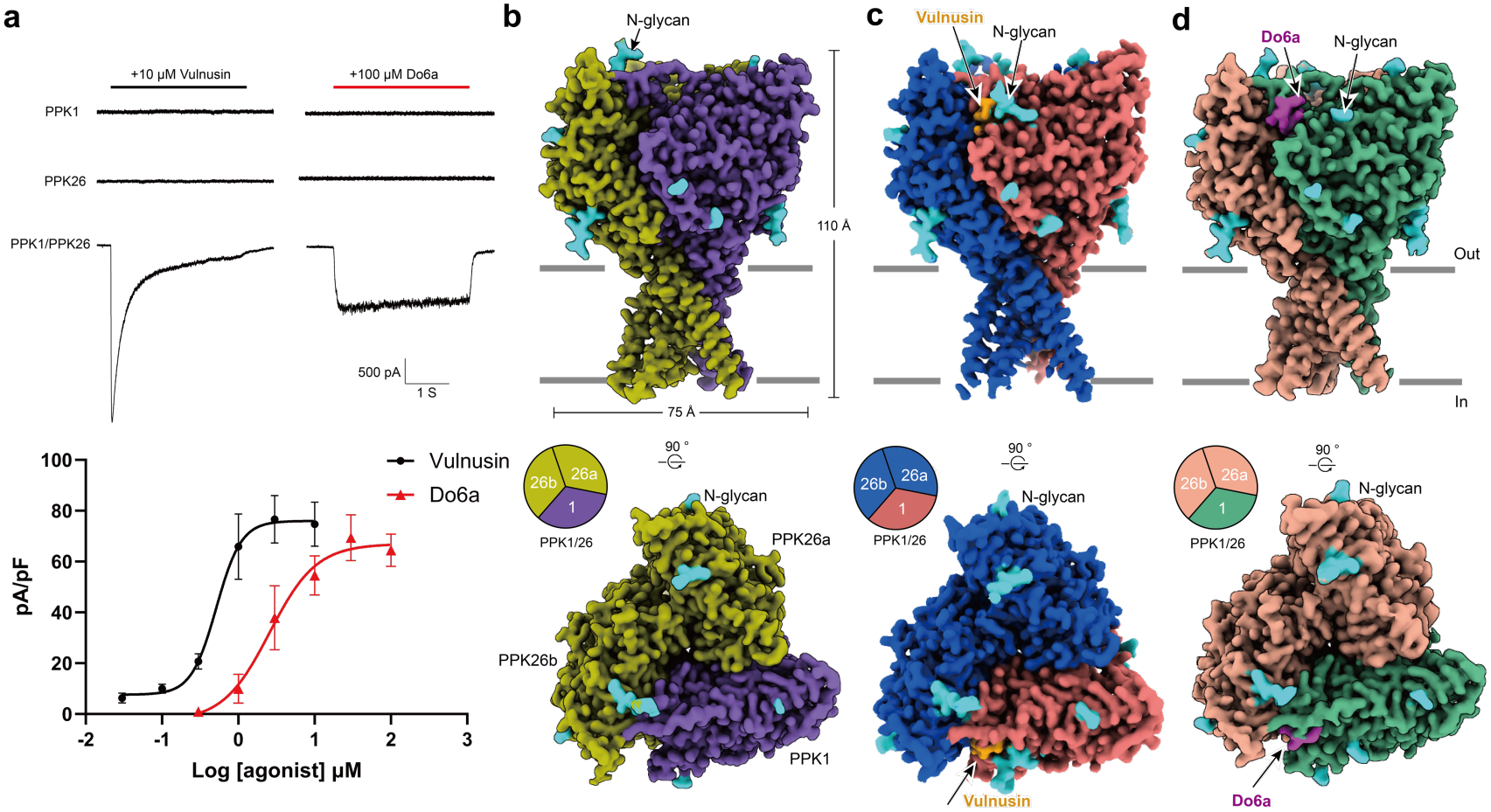
Functional characterization and overall structure of PPK1/PPK26. **a,** Top, representative whole-cell current traces recorded at a membrane potential of −70 mV from Sf9 cells expressing PPK1, PPK26, and PPK1/PPK26 during application of 10 µM Vulnusin or 100 µM Do6a. Bottom, Concentration-response curves from cells coexpressing PPK1 and PPK26. Data are mean ± s.e.m.; n ≥ 6 cells. **b-d,** Cryo-EM reconstructions of the PPK1/PPK26 complex in apo state (**b**), in complex with 1 mM Vulnusin (**c**), and in complex with 1 mM Do6a (**d**), viewed parallel to the membrane (top) and from the extracellular side (bottom). The schematics indicate the arrangement of one PPK1 subunit and two PPK26 subunits. PPK1 and PPK26 are shown in purple and olive in PPK^apo^ (**b)**, coral pink and blue in PPK^Vul^ (**c)**, or green and salmon in PPK^Do6a^ (**d)**, respectively. Vulnusin, Do6a and glycan densities are shown as orange, purple and cyan, respectively, and are indicated by arrows. Gray lines indicate approximate membrane boundaries.

We next asked how the two peptides bind PPK1/PPK26 and whether their contrasting gating kinetics are accompanied by distinct binding sites or channel conformations. We determined cryo-EM structures of the channel purified from HEK293 cells in the apo (PPK^apo^), Vulnusin-bound (PPK^Vul^) and Do6a-bound (PPK^Do6a^) states at overall resolutions of 2.8-3.2 Å (Fig. 1b-d, Extended Data Fig. 1-5, Extended Data Table 1). For both peptide-bound samples, the peptide was added at a saturating concentration of 1 mM. Throughout cryo-EM data processing, we consistently observed a single conformation in each peptide-bound dataset. Well-resolved density, together with distinct features at the subunit interfaces and glycosylation sites, enabled unambiguous subunit identification and residue assignment. All three structures revealed a heterotrimer containing one PPK1 and two PPK26 subunits. We designated the two PPK26 subunits PPK26a and PPK26b in counterclockwise order when viewed from the extracellular side (Fig. 1b-d). Each subunit contains a hand-like extracellular domain (ECD) comprising finger, knuckle, β-ball, thumb and palm regions, and a transmembrane domain (TMD) containing helices TM1 and TM2 in an ASIC1-like domain-swapped arrangement^23,28^ (Extended Data Fig. 1g,h). This characteristic DEG/ENaC architecture is retained despite substantial sequence divergence: PPK1 and PPK26 share 33.9% sequence identity and 51.4% similarity with each other, but only approximately 16-20% identity and 29-34% similarity with FaNaCs, ENaCs and ASICs (Extended Data Fig. 6). The pre-TM1 re-entrant loop was resolved only in PPK26a in PPK^apo^ and PPK^Do6a^. Poor density for the corresponding loops in the other subunits and states suggests local conformational flexibility; these regions were therefore excluded from subsequent structural comparisons.

Both peptides bind to the same pocket at the PPK26b-PPK1 interface, corresponding spatially to the acidic pocket in chicken ASIC1 (cASIC1)^23,26^ (Fig. 1b-d). Despite occupying the same site, they are associated with markedly different structural changes. Relative to the PPK^apo^, PPK^Vul^ and PPK^Do6a^ had overall RMSDs of 4.24 Å over 1,433 Cα pairs and 0.76 Å over 1,472 Cα pairs, respectively. PPK^Vul^ showed greater pocket contraction and asymmetric rearrangements extending through the lower palm and ECD-TMD coupling region to the TMD. PPK^Do6a^ largely resembled the apo structure, with changes concentrated around the binding pocket. Neither ligand-bound structure showed pronounced pore dilation relative to the apo state. The closed pore and lower-palm rearrangements in PPK^Vul^ resemble features of desensitized ASIC structures, supporting its assignment to a desensitized-like state^26,29^. In contrast, PPK^Do6a^ retains an apo-like conformation outside the ligand-binding pocket. Although this structure could represent a pre-open intermediate state, the limited rearrangements in the ECD-TMD coupling region and pore do not allow a confident assignment. We therefore describe PPK^Do6a^ as a ligand-bound nonconducting conformation.

### Distinct knuckle-finger interactions in the PPK1/PPK26 heterotrimer

Across all cryo-EM datasets, we observed only one heteromeric assembly, containing one PPK1 and two PPK26. Extensive intersubunit contacts span the ECD and TMD. The knuckle-finger contacts at the top of the ECD are particularly distinctive: their packing differs among the three interfaces, and these regions also help shape the peptide-binding pocket (Fig. 2). We therefore first compare the subunit interactions here and describe how Vulnusin and Do6a recognize the pocket in the next section.

**Figure 2.**
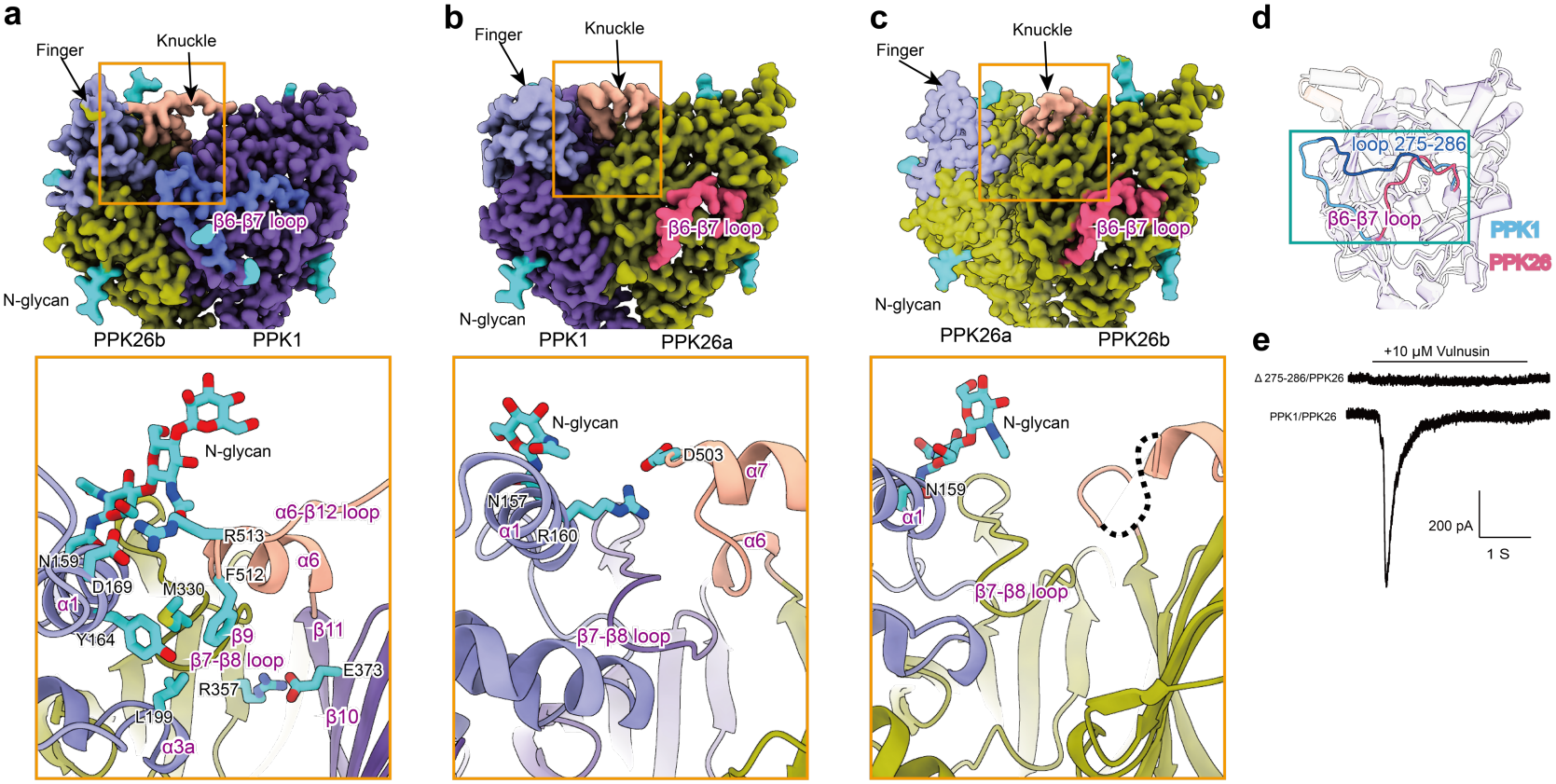
Distinct knuckle-finger interactions at the three subunit interfaces. **a-c,** Views of the PPK^apo^ cryo-EM reconstruction (top) and enlarged models (bottom) at the PPK26b-PPK1 (**a**), PPK1-PPK26a (**b**) and PPK26a-PPK26b (**c**) interfaces. Orange boxes mark the enlarged regions. PPK1 and PPK26 are shown in purple and olive, respectively, with finger and knuckle regions highlighted in lavender and salmon (black arrows). Selected side chains and N-linked glycans are shown as sticks, with carbon atoms colored in cyan. The dashed line in **c** indicates an unresolved segment of the PPK26b knuckle. **d,** Superposition of PPK1 and PPK26, with their β6-β7 loops highlighted in blue and pink, respectively. PPK1 residues 275-286, deleted in the construct tested in **e**, are highlighted in dark blue. **e,** Representative whole-cell currents from cells expressing PPK1/PPK26 or PPK1(Δ275-286)/PPK26. The bar indicates application of 10 μM Vulnusin. n ≥ 3 cells.

In the apo structure, α6 of the PPK1 knuckle packs closely against the PPK26b finger domain, forming a compact, interlocking arrangement (Fig. 2a). R513 (PPK1) on α6 forms a salt bridge with D169 (PPK26b). Nearby, F512 (PPK1) fits into a hydrophobic environment formed by Y164, L199 and M330 (PPK26b), contacting both the finger domain and the adjacent β7-β8 loop. A glycan attached to N159 (PPK26b) lies alongside α6. Farther down the interface, a second salt bridge connects E373 (PPK1) to R357 (PPK26b), extending the contact network beyond the knuckle-finger region. This interaction network may provide a stable framework for the binding pocket and favor this subunit pairing. By contrast, the PPK26a knuckle makes less contact with the PPK1 finger, including a salt bridge between D503 (PPK26a) and R160 (PPK1). The PPK26a knuckle also has poorer local density than the PPK1 knuckle, suggesting greater local flexibility (Fig. 2b). At the remaining PPK26a-PPK26b interface, much of the PPK26b knuckle is unresolved, suggesting that the local knuckle-finger contacts may be weakest at this interface (Fig. 2c). The three interfaces therefore differ not only in their contacting residues but also in how closely the knuckle and finger domains pack together. In heteromeric ENaC, by comparison, the three interfaces retain a largely similar overall arrangement in this region despite differences in their interacting residues^30^.

In addition to their distinct knuckle-finger interactions, PPK1 and PPK26 differ markedly in the sequence and structure of the β6-β7 loop. At the PPK26b-PPK1 interface, this loop extends from PPK1 towards PPK26b, and contribute to the ligand-binding pocket (Fig. 2d). Truncating residues 275-286 in PPK1 to shorten the loop to a length similar to that in PPK26 markedly reduced PPK1 expression and eliminated detectable channel currents (Fig. 2e, Extended Data Fig. 1i,j). These results suggest that the loop supports normal PPK1 expression, potentially through effects on protein stability or trafficking. The loss of current may therefore arise largely from reduced expression rather than disruption of a direct intersubunit contact or ligand binding.

### Recognition of Vulnusin and Do6a, and distinct conformations of the ligand-binding pocket

Both Vulnusin and Do6a are well resolved and adopt a similar bound conformation, with a short α-helical segment extending deep into the PPK26b-PPK1 pocket (Fig. 3, Extended Data Fig. 7, 8). Both peptides contain hydrophobic residues in their N-terminal, central and C-terminal regions, separated by conserved S2’, P3’ and S8’ residues. One major difference is at position 7′. Vulnusin contains a positively charged lysine, whereas Do6a contains a nonpolar alanine.

**Figure 3.**
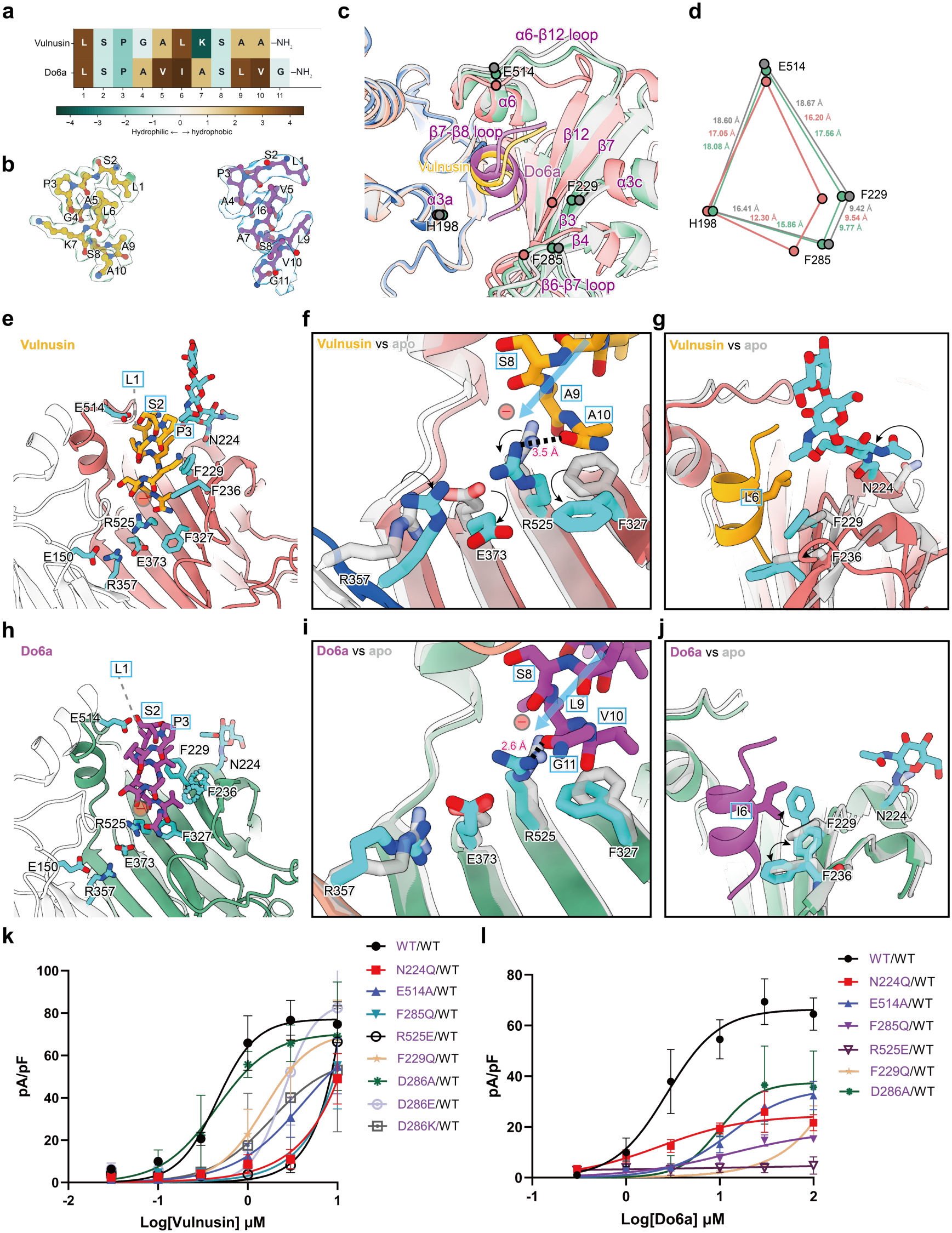
Peptide recognition and distinct binding-pocket conformations. **a,** Sequences of Vulnusin and Do6a, colored by hydrophobicity. Both peptides are C-terminally amidated (-NH₂). **b,** Models of Vulnusin (left) and Do6a (right) fitted into their cryo-EM densities. The peptides are shown in orange and purple, respectively. **c,** Superposition of the PPK^apo^, PPK^Vul^ and PPK^Do6a^ pockets, with PPK^apo^ shown in grey, PPK^Vul^ in coral pink and PPK^Do6a^ in green, respectively. **d**, Pocket dimensions defined by Cα atoms of H198 (PPK26b) and E514, F229 and F285 (PPK1). Circles mark residue positions; connecting lines indicate measured distances (Å), using the colour scheme in **c**. **e-j,** Ligand-binding pocket overviews for Vulnusin (**e**) and Do6a (**h**), and comparisons with PPK^apo^ in the lower (**f, i**) and upper (**g, j**) pocket. PPK1 follows the color scheme in **c**. PPK26b is shown in white, and the PPK^apo^ overlays in light grey. In **f, i**, dashed lines indicate interactions with distances in Å; blue arrows and minus signs indicate the negative end of the peptide helix dipole. Black arrows indicate local rearrangements relative to PPK^apo^. Both F236 side-chain conformations are shown in **j**. **k-l,** Concentration-response curves for Vulnusin (**k**) and Do6a (**l**) in Sf9 cells expressing WT or mutant channels. Genotypes are given in PPK1/PPK26 order. Data are mean ± s.e.m.; n ≥ 3 cells.

The two peptides share a similar overall binding mode (Fig. 3e,h, Extended Data Fig. 7a-f). The conserved N-terminal L1’-S2’-P3’ segment flanks the pocket entrance, and is anchored by an interaction between E514 (PPK1) and the backbone amide nitrogen of S2′. Follow a turn at P3′, each peptide extends into the pocket as a short α-helix surround by aromatic residues. At the base of the pocket, R525 (PPK1) locates in a local electrostatic environment that includes E373 (PPK1), and E150 and R357 (PPK26b). R525 interacts with the carbonyl oxygen of the C-terminal amide and lies near the negative end of the helix dipole^31^. The binding site and mode differ from the those observed in neuropeptide-bound FaNaCs and PcTx1- or MitTx-bound ASICs^24,25,28,32^ (Extended Data Fig. 8).

Vulnusin binding induces a substantially more contracted pocket than Do6a binding (Fig. 3c,d, Extended Data Fig. 7c). Structural comparisons suggest three major differences. First, in the lower pocket of PPK^Vul^, the F327 and E373 side chain reorients downwards, disrupting the local electrostatic interaction and exposing a more positive electrostatic surface in the lower pocket (Fig. 3f, Extended Data Fig. 7g,n). Although Do6a has a longer, bulkier C-terminal segment, PPK^Do6a^ undergoes only small adjustments to accommodate the peptide and retains a less positive lower-pocket surface, similar to PPK^apo^ (Fig. 3i, Extended Fig. 7j,m,o). Second, in the upper pocket of PPK^Vul^, a rigid-body movement of the upper palm domain brings F229, F236 and the N224-linked glycan towards Vulnusin (Fig. 3g, Extended Data Fig. 7h). Three sugar groups are well resolved, partially covering and potentially interacting with the N-terminus of Vulnusin, inducing pocket closure. During this process, the side chain orientations of F229 and F236 are retained. By contrast, in PPK^Do6a^, F229 flips upwards, and an alternative side-chain conformation of F236 is resolved near I6′ (Fig. 3j, Extended Data Fig. 7k). These local rearrangements may accommodate the differently branched I6′ side chain. Packing around I6’ may also impose steric constraints that prevent the larger palm shift seen in PPK^Vul^ and limit the approach of the N224-linked glycan to the peptide. Third, K7’ in Vulnusin forms a hydrogen bond with D286, whereas A7’ at the corresponding position in Do6a lacks this additional interaction (Extended Data Fig. 7a,b,i,l).

We further combined mutagenesis and electrophysiology to test the contributions of key pocket residues to peptide recognition (Fig. 3k,l, Extended Data Fig. 9). We selected E514 and R525 at the shared polar interaction sites, F285 and F229 in the aromatic cradle, and N224 and D286 involved in unique interaction with Vulnusin but not Do6a. Most substitutions at the shared polar contact sites and in the aromatic cradle produced rightward shifts in the dose-response curves, consistent with reduced apparent potency (Fig. 3k,l). For Do6a, F229Q responses increased mainly at the highest concentrations tested, whereas R525E produced only small currents across the tested range. N224Q, which removes the N-linked glycosylation site, shifted the Vulnusin dose-response curve to higher concentrations. By contrast, it mainly reduced Do6a-evoked current density, with little apparent change in concentration dependence. This difference is consistent with the additional contacts between the N224-linked glycan and Vulnusin (Fig. 3k,l). Unexpectedly, D286A, which removes the interaction with Vulnusin K7’, had little effect on Vulnusin potency or desensitization. Substituting D286 with glutamate or lysine, however, shifted the Vulnusin dose-response curves towards higher concentrations. These results suggest the specific K7′-D286 interaction observed only in Vulnusin but not Do6a makes a limited contribution to Vulnusin potency or desensitization, whereas lengthening the acidic side chain or reversing its charge may disrupt local steric or electrostatic compatibility. Together, these results support shared and peptide-specific contributions of pocket residues to ligand recognition, consistent with the structural comparisons, but do not explain the contrasting desensitization kinetics.

### Do6a I6′ residue confers its slow desensitization

Of the three major structural differences in peptide recognition, the K7′-D286 interaction is not required for fast desensitization, as shown above. We therefore focused on the differences in the lower and upper pocket and synthesized four peptide variants to investigate the molecular basis underlying their contrasting kinetics (Fig. 4a).

**Figure 4.**
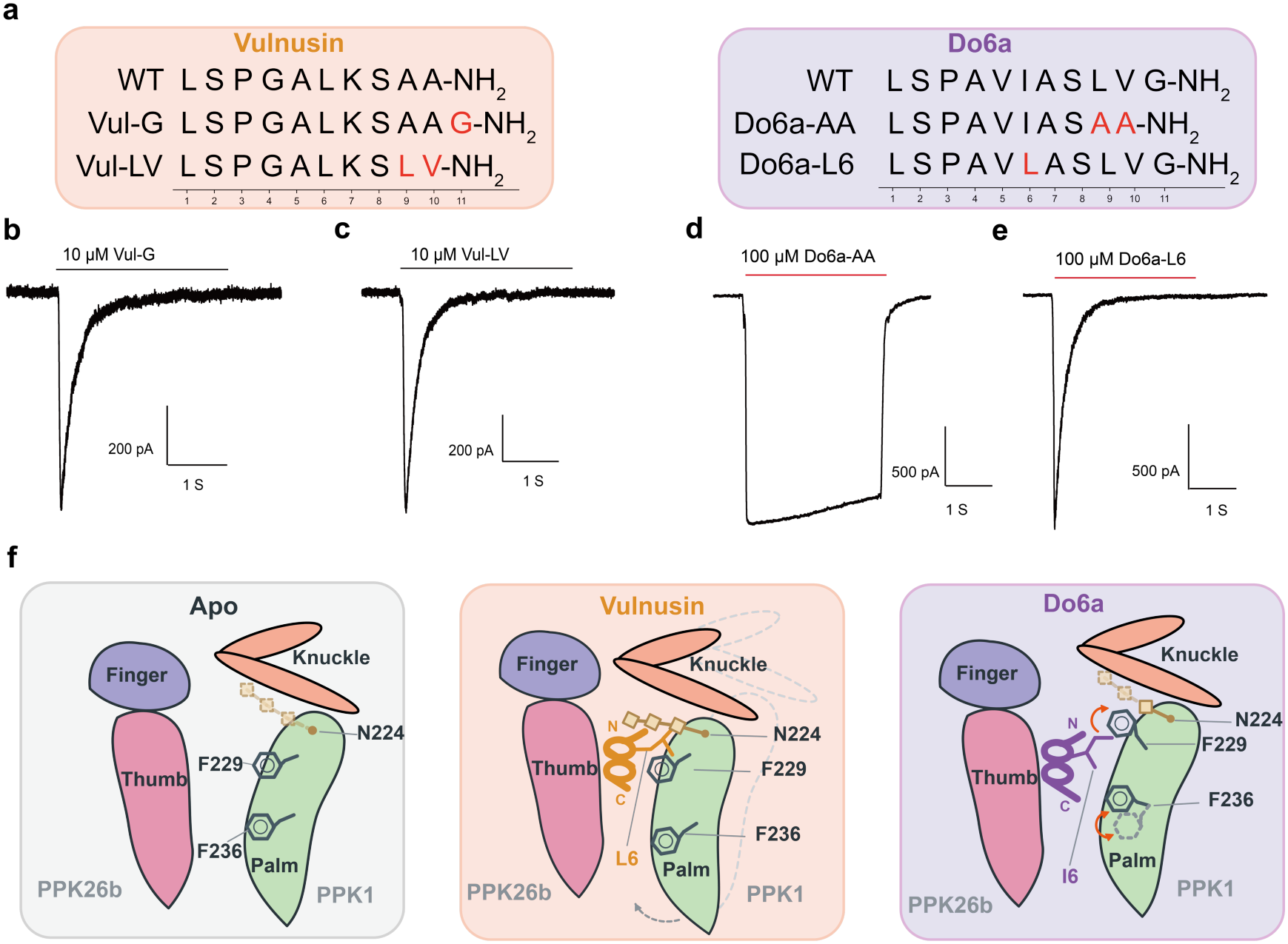
Do6a I6′ residue confers slow desensitization. **a,** Sequences of Vulnusin and its variants (left) and WT Do6a and its variants (right). Added or substituted residues are shown in red. All peptides are C-terminally amidated (-NH₂). **b-e,** Representative whole-cell currents from Sf9 cells coexpressing PPK1 and PPK26, evoked by 10 µM Vul-G (**b**), 10 µM Vul-LV (**c**), 100 µM Do6a-AA (**d**), or 100 µM Do6a-L6 (**e**). Vul-G and Vul-LV retained fast desensitization. Do6a-AA retained slow desensitization. Horizontal bars indicate peptide application. **f,** Proposed model of binding-pocket rearrangements, shown for PPK^apo^ (left), PPK^Vul^ (middle) and PPK^Do6a^ (right). The PPK26b finger and thumb domains are shown in lavender and rose pink, respectively, and the PPK1 knuckle and palm domains are shown in salmon and light green, respectively. Squares outlined in brown represent the N224-linked glycan; solid outlines indicate well-resolved density in PPK^Vul^, whereas dashed outlines mark poorly resolved regions in PPK^apo^ and PPK^Do6a^. Hexagons represent the aromatic rings of F229 and F236. Vulnusin and Do6a are shown in orange and purple, respectively, with L6′ and I6′ labelled. Dashed outlines and arrows indicate domain shifts and side-chain reorientations.

We first asked whether differences at the peptide C terminus could explain the contrasting kinetics, as Vulnusin binding is associated with rearrangement of the lower pocket. To test whether peptide length and the position of the terminal amide influence desensitization, we added a terminal amidated glycine to Vulnusin (Vul-G), matching the length of Do6a. Vul-G retained fast desensitization (Fig. 4b). We next asked whether the bulkier L9′ and V10′ side chains of Do6a would restrict pocket contraction and thereby slow desensitization. Replacing A9′-A10′ in Vulnusin with L9′-V10′ (Vul-LV) still produced rapidly desensitizing currents (Fig. 4c). Conversely, replacing the terminal L9′-V10′-G11′ segment of Do6a with A9′-A10′ (Do6a-AA) retained slow desensitization (Fig. 4d). These C-terminal changes were therefore insufficient to switch either peptide’s desensitization profile.

We then turned to the upper pocket, where branched side chain of Do6a I6′ near F229 and F236 may restrict the larger contraction observed with Vulnusin. Replacing I6′ in Do6a with leucine, the corresponding residue in Vulnusin, produced rapidly desensitizing currents (Fig. 4e). Thus, a single substitution at position 6′ was sufficient to convert the slowly desensitizing Do6a response to fast desensitization. We therefore propose that Vulnusin favors rapid desensitization through a larger pocket contraction accompanied by local lower-pocket rearrangements and upper-pocket closure. Do6a binds similarly, but its I6′ side chain may act as a steric “brake” to prevent further pocket contraction, delaying entry into desensitization and allowing sustained whole-cell currents (Fig. 4f).

### Asymmetric conformational changes and conserved transmembrane pore function

In PPK^Vul^ and PPK^Do6a^, the distinct pocket interactions are accompanied by different conformational changes beyond the binding site (Fig. 5, Extended Data Fig. 10). Superposition of either the trimeric channels or individual subunits reveals larger differences between PPK^Vul^ and PPK^apo^ than between PPK^Do6a^ and PPK^apo^. After individual-subunit alignment, the largest changes in PPK^Vul^ occur within PPK1 and PPK26b, the two subunits forming the peptide-binding pocket. Overall alignment further reveals unequal movements of the three subunits. Viewed from the extracellular side, the ECDs of PPK1 and PPK26b rotate clockwise by approximately 12.8° and 6.0°, respectively, whereas the ECD of PPK26a shows negligible rotation. The TMDs rotate in the opposite direction, by 13.0°, 14.6° and 11.2° for PPK1, PPK26b and PPK26a, respectively (Fig. 5a-b). Relative to PPK^apo^, the distances between the finger domain (calculated by the center of mass) decrease by 3.1 Å for PPK1-PPK26b and 3.2 Å for PPK26b-PPK26a, but increase by 1.0 Å for PPK1-PPK26a. In PPK^Do6a^, all three distances decrease by approximately 0.8 Å (Fig. 5c). Therefore, both peptides alter the arrangement of the ECDs, but the larger pocket contraction in PPK^Vul^ is accompanied by a more pronounced and asymmetric rearrangement of the heterotrimer.

**Figure 5.**
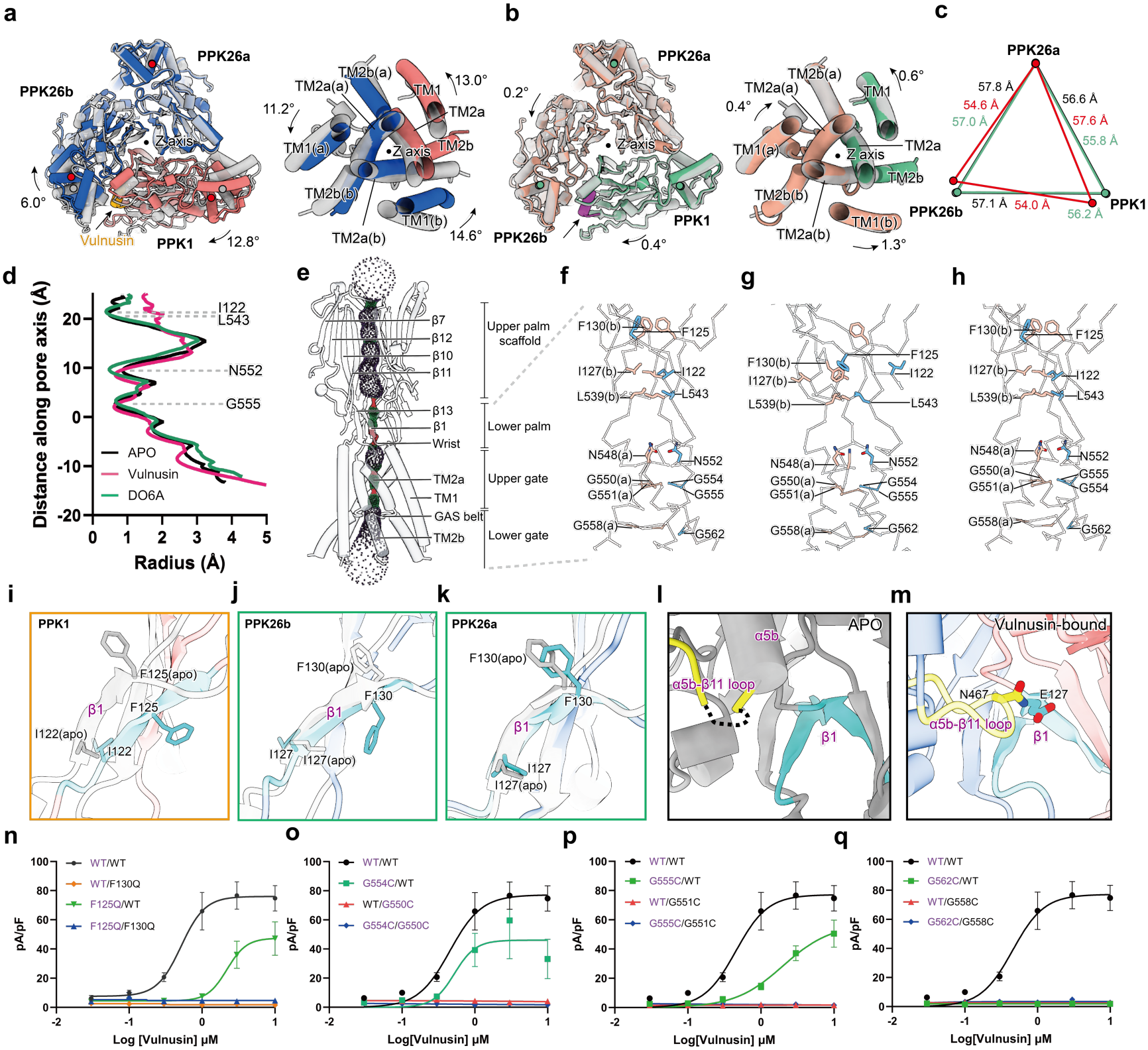
Asymmetric conformational changes and conserved pore architecture of PPK1/PPK26. **a,b,** Top-down views of the ECDs (left) and TMDs (right) of PPK^Vul^ (**a**) and PPK^Do6a^ (**b**), superposed on PPK^apo^, shown in gray. PPK1 and PPK26 are shown in coral pink and blue in **a**, and green and salmon in **b**, respectively. Vulnusin and Do6a are shown in orange and purple. Curved arrows and angles indicate rotations relative to PPKapo. **c,** Distances between the finger domains in PPK^apo^ (black), PPK^Vul^ (red), and PPK^Do6a^ (green), calculated by the center of mass and given in Å. **d,** Pore-radius profiles for the PPK^apo^, PPK^Vul^, and PPK^Do6a^, shown in black, magenta and green, respectively. **e,** Side view of the central vestibule and pore, with surrounding structural elements labelled. **f-h,** Residues lining the central vestibule, wrist and transmembrane pore in PPK^apo^ (**f**), PPK^Vul^ (**g**), and PPK^Do6a^ (**h**). **i-k,** Lower-palm overlays of PPK^Vul^ and PPK^apo^, highlighting F125/I122 in PPK1 (**i**) and F130/I127 in the two PPK26 subunits (**j,k**). **l, m,** Thumb-β1 interface in PPK^apo^ (**l**) and PPK^Vul^ (**m**). The α5b-β11 loop and β1 strand are highlighted in yellow and cyan, respectively. The dashed line in **l** marks residues 464-470, which are unresolved in PPK^apo^ but resolved in PPK^Vul^ (**m**). **n-q**, Vulnusin concentration-response curves for WT and mutant channels carrying glutamine substitutions at F125/F130 (**n**) or cysteine substitutions at G554/G550 (**o**), G555/G551 (**p**) or G562/G558 (**q**). Residue numbering and genotypes are given in PPK1/PPK26 order. Data are mean ± s.e.m.; n ≥ 3 Sf9 cells.

These differences extend into the lower palm and wrist, which connect the peptide-binding region to the transmembrane helices. In PPK^Vul^, rearrangement of β1 reorients F125 (PPK1) and F130 (PPK26b) toward the TMD, while F130 (PPK26a) remains largely unchanged (Fig. 5g,i-k). The β1-β13 sheet remains intact, but shifts in I122/I127 and L543/L539, using PPK1/PPK26 numbering, reshape local structures in the central extracellular vestibule and adjacent wrist (Fig. 5g). The corresponding changes are smaller in PPK^Do6a^, which lacks the pronounced F125/F130 reorientation (Fig. 5h). In addition, the α5b-β11 loop (residues 464-470) of the PPK26b thumb, unresolved in the apo and Do6a-bound structures, is well resolved in PPK^Vul^ and interact with the adjacent β1 strand of PPK1 (Fig. 5l-m). Mutations in the lower palm region altered channel responses: PPK1^F125Q^/PPK26 increased the estimated Vulnusin EC₅₀ approximately fourfold, whereas PPK26^F130Q^ eliminated detectable currents when paired with either wild-type PPK1 or PPK1^F125Q^ (Fig. 5n).

At the ECD-TMD junction, lateral fenestrations provide access from the extracellular solution to the central pore. Across all three structures, the resolved pore below N552 (PPK1) retains a similar geometry, including a narrow constriction near G555 (Fig. 5d-h). Thus, the extensive extracellular rearrangements in PPK^Vul^ coexist with a constricted pore, consistent with its desensitized-like assignment. PPK^Do6a^ also undergoes extracellular rearrangement, but retains a coupling region closer to the apo conformation. Together with the rapidly desensitizing Vulnusin response and the more sustained Do6a response, these comparisons suggest that the two peptides favor different conformations along the gating cycle.

Within the conserved pore, N552, G554 and G555 of PPK1 and their PPK26 counterparts N548, G550 and G551 line the upper-gate region. The GAS motif lies below this region and connects TM2a to TM2b. The pre-TM1 re-entrant loops were incompletely resolved, preventing reliable comparison of the putative lower gate. To examine the functional conservation of the pore, we tested the DEG/ENaC blocker diminazene and introduced cysteine substitutions at conserved glycine residues^24,33,34^(Fig. 5o-q, Extended Data Fig. 11). Diminazene inhibited PPK1/PPK26 currents. Substitution of any of the three PPK26 glycine residues - G550, G551 or G558 - alone or together with its PPK1 counterpart eliminated detectable responses to 10 μM Vulnusin. The corresponding PPK1 substitutions had distinct effects: G562C eliminated detectable currents, G555C retained measurable responses and G554C slowed desensitization. These differences may partly reflect the 1:2 stoichiometry, because each PPK26 substitution affects two subunits rather than one, although subunit-specific structural differences may also contribute.

### pH-independent channel activation

Because the PPK peptide-binding pocket corresponds spatially to the ASIC acidic pocket, we tested whether extracellular acidification affects Vulnusin-evoked activation (Extended Data Fig. 12). In whole-cell recordings, lowering extracellular pH to 5.5 evoked small, sustained currents in both transfected and nontransfected Sf9 cells, suggesting an endogenous acid-sensitive conductance. After subtraction of this background current, Vulnusin-evoked responses were comparable at pH 5.5 and 7.3, indicating little effect of acidification under the conditions tested (Extended Data Fig. 12a-d). Comparison with cASIC1 revealed differences in surface electrostatic potentials (Extended Fig. 12e-j). In ASIC1, acidic residues in the β6-β7 loop face the pocket and contribute to its negative electrostatic surface and proton-dependent gating. The PPK1/PPK26 pocket also contains multiple acidic residues, but a greater number of basic residues gives it a largely neutral electrostatic surface. Moreover, acidic side chains in the corresponding β7-β8 loop of PPK26b point away from the pocket. These differences may reflect evolutionary divergence in stimulus recognition between proton-sensitive ASICs and peptide-gated PPK1/PPK26.

## Mechanism and Discussion

In this study, we characterized the distinct electrophysiological responses of PPK1/PPK26 to Vulnusin and Do6a. Our electrophysiological and structural studies suggest mechanisms underlying the heteromeric channel assembly, peptide recognition and channel activation and desensitization, providing a molecular basis for nociception associated with mechanical injury and venom exposure (Fig. 6). The distinct subunit interfaces allow only one Vulnusin or Do6a binding at the PPK26b/PPK1 pocket, spatially corresponding to the acidic pocket in ASIC channels. Vulnusin evokes rapidly desensitizing currents and is associated with greater pocket contraction and asymmetric rearrangements extending through the ECD-TMD coupling region to the pore. By contrast, Do6a evokes sustained currents, while its bound structure shows smaller changes, largely confined to the pocket. Replacing Do6a I6′ with leucine switches slow to fast desensitization, supporting a model in which I6′ packing restricts pocket contraction and delays entry into desensitization. We hypothesize PPK^Vul^ represents a ligand-bound desensitized state, whereas PPK^Do6a^ represents a ligand-bound nonconducting conformation. The different properties with similar peptides in desensitization is reminiscent of previous studies on AMPA receptors - subtle changes in agonist may alter their activation kinetics^35,36^, and the partial agonist kainate with sustained whole-cell current resulted in a single nonconducting pre-active structure^37^. Our findings show that a single substitution in a short, partly helical peptide can switch desensitization kinetics, suggesting that ligand design could tune desensitization as well as channel activation.

**Figure 6.**
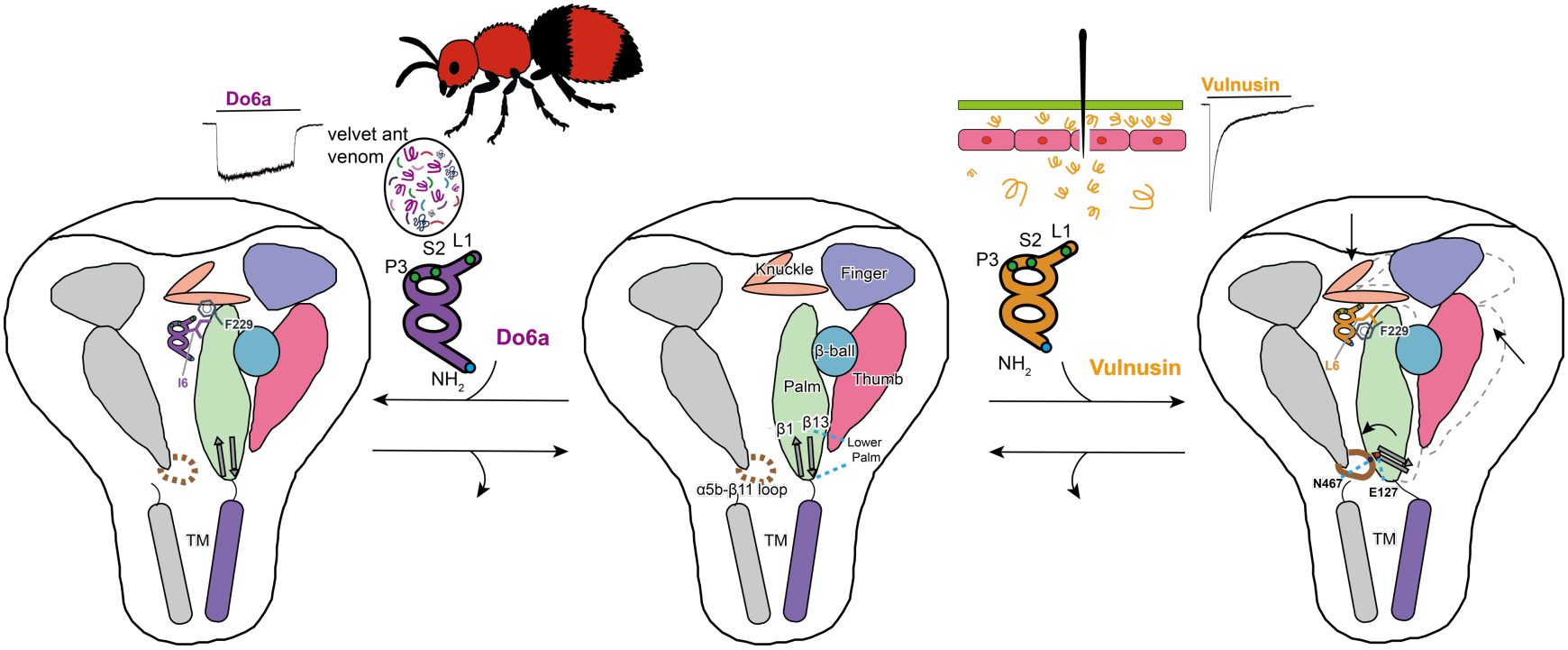
Proposed model of PPK1/PPK26-mediated nociception following mechanical injury and velvet-ant venom exposure. Left, the velvet-ant venom peptide Do6a evokes sustained, slowly desensitizing currents and is associated with limited pocket rearrangements. Its I6′ side chain may restrict further pocket contraction and delay desensitization. Middle, PPK1/PPK26 in the apo resting state. Right, wound-released Vulnusin evokes rapidly desensitizing currents and is associated with greater pocket contraction and asymmetric rearrangements extending through the ECD-TMD coupling region towards the pore. The ligand-bound cartoons depict nonconducting conformations. Do6a and Vulnusin are shown in purple and orange, respectively. The finger, knuckle, β-ball, thumb and palm regions are shown in lavender, salmon, teal blue, rose pink and light green, respectively. The adjacent subunit is shown in grey, and the depicted transmembrane helices are shown in grey and purple. Dashed domain outlines indicate ECD movement in PPK^Vul^ related to PPK^apo^, and arrows indicate structural rearrangements. The α5b-β11 loop is shown with dashed lines where unresolved in PPK^apo^ and PPK^Do6a^.

While this manuscript was in preparation, an independent study reported a Vulnusin-bound PPK1/PPK26 structure with modest pore dilation, while also considering pre-open and desensitized interpretations^38^. Their Vulnusin-bound structure and our PPK^Vul^ were overall similar, with an overall RMSD of 0.514 Å over 1,319 Cα pairs. The differences are concentrated in the TMD and may partly reflect differences in detergent conditions. Open-state structures and further functional analysis, ideally under comparable membrane conditions, will be needed to establish how these ligand-bound conformations relate to the full gating cycle.

## Method

### Constructs of Drosophila PPK1 and PPK26

Full-length *Drosophila* PPK1 gene (UniProt code Q7KT94), *Drosophila* PPK26 gene (UniPort code Q9VS73) were synthesized and subcloned into the pEG BacMam vector for baculovirus-mediated expression in both insect Sf9 cells and mammalian HEK293 cells^39^. PPK1 was expressed with an N-terminal twin-Strep tag, a cyan fluorescent protein (mCerulean) and a 3C protease site. PPK26 carried an N-terminal 8 × His tag, followed by a yellow fluorescent protein (mVenus) and a 3C protease cleavage site.

### Cell culture and BacMam virus generation

HEK293S GnTI^-^ cells were maintained in FreeStyle 293 Expression Medium supplemented with 1 % (v/v) fetal bovine serum (FBS) at 37 ℃ with 8 % CO_2_. *Spodoptera frugiperda* Sf9 cells were maintained in Sf-900 III SFM medium at 27 ℃. The PPK1 and PPK26 BacMam viruses were generated using Bac-to-Bac baculorvirus system and were used for expression in Sf9 cells for electrophysiology and in HEK293S GnTI^-^ cells for protein purification. Briefly, the PPK1 and PPK26 plasmids were separately transformed into competent *E. coli* DH10Bac cells to generate recombinant bacmids. Each bacmid was then transfected into Sf9 cells, which were cultured for 5 days to generate P1 virus. Then, P1 virus was added to fresh Sf9 cells at a ratio of 1:1000 (v/v), and P2 virus was harvested after a further 5 days.

### Whole-Cell Patch-Clamp electrophysiology

Sf9 cells were co-infected with BacMam virus encoding wild-type or mutant *Drosophila* PPK1 and PPK26. The two viruses were mixed at a 1:1 ratio and added at 5% (v/v) to 2 mL of Sf9 cells (0.5-1 × 10⁶ cells/mL). Infected cells were maintained at 27 °C for 36-48 h before recording.

Vulnusin, Do6a and their derivatives were custom-synthesized by GenScript. The peptides had purities of 98.0-99.4%, as determined by high-performance liquid chromatography, and their molecular masses were confirmed by electrospray ionization-mass spectrometry. Vulnusin, Do6a and diminazene aceturate (Merck) were dissolved in water at stock concentrations of 100 mM, 10 mM and 10 mM, respectively, and diluted in the experimental solution before use. The 100 mM Vulnusin stock could be stored at −80 °C and yielded responses comparable to those obtained with freshly prepared solutions. In contrast, Do6a and its derivatives required fresh preparation before each experiment.

Whole-cell recordings were performed at 22-25 °C using a MultiClamp 700B amplifier (Axon Instruments) with signals digitized via Digidata 1550B (Axon Instruments) at sampled at 10 kHz (pClamp software). Peptides were applied using an RSC-200 rapid solution-exchange system. Recording pipettes were pulled from borosilicate glass capillaries with filaments using a micropipette puller (P-1000, Sutter Instrument) and polished to a resistance of 3-6 MΩ. The intracellular solution contained (in mM): 133 KGluA, 10 HEPES, pH 7.3, 5 EGTA, 1 MgCl_2_, and 1 CaCl_2_. The extracellular solution contained (in mM): 127 NaCl, 3 KCl, 10 HEPES, pH 7.3, 10 Glucose, 1 MgCl_2_, and 2.5 CaCl_2_. Cells were voltage-clamped at −70 mV.

Current amplitudes were measured using Igor Pro 9 (WaveMetrics). Data were analyzed using Igor Pro 9 (WaveMetrics) and Prism v.10.0 (GraphPad software). The desensitization time course was quantified by fitting the decay from the peak with a double-exponential function, and results are reported as a weighted time constant (τw): τw=[If/(If+Is)]×τf+[Is/(If+Is)]×τs, where τf and τs are the fast and slow time constants, and If and Is are their respective amplitudes.

For concentration-response measurements, increasing concentrations of Vulnusin, Do6a or their derivatives were applied, with a 3-min recovery interval between applications. Data were fitted by four-parameter nonlinear regression with a variable Hill slope. Where the data did not adequately constrain EC_50_, changes in concentration dependence were described qualitatively rather than quantified as fold changes in EC_50_. For recordings at pH 5.5, cells were washed with extracellular solution at pH 7.3 for 3 min between successive peptide applications, and currents elicited by acidification alone were subtracted as background. Vulnusin-evoked currents were normalized as I/Imax, where Imax is the maximum current at the corresponding extracellular pH. The normalized concentration-response curves were fitted using a normalized response model. The sample size, n, denotes the number of independently recorded cells.

### Expression and purification of *Drosophila* PPK1/PPK26 complex

HEK293S GnTI^-^ suspension cells were infected at a density of 3×10^6^ cells/ml with a 1:1 mixture of BacMam viruses (10 % v/v) encoding PPK1 and PPK26. After 8-12 h, sodium butyrate was added to a final concentration of 10 mM, and the culture temperature was lowered to 30 °C. Cells were harvested 60 h after infection. Cell pellets were resuspended and lysed for 2 h at 4 °C in buffer A containing 20 mM Tris, pH 8.0, 150 mM NaCl, 1% (w/v) glyco-diosgenin (GDN; Anatrace), 0.8 μM aprotinin, 2 μg/mL leupeptin and 2 μM pepstatin A. Insoluble material was removed by centrifugation at 39,190 × g for 1 h. The supernatant was filtered through a 0.45-μm polyethersulfone membrane and incubated with Strep-Tactin resin for 1 h at 4 °C. The resin was washed extensively with buffer B containing 20 mM Tris, pH 8.0, 150 mM NaCl and 0.01% (w/v) GDN. Protein was eluted with buffer B supplemented with 5 mM desthiobiotin. The eluate was then incubated with TALON resin for 30 min. After washing with buffer B supplemented with 10 mM imidazole, protein was eluted with buffer B supplemented with 200 mM imidazole. The TALON eluate was concentrated and incubated with 3C protease at a protease-to-protein ratio of 1:20 (w/w) for 2 h on ice to remove the N-terminal tags. The sample was further purified by size-exclusion chromatography using a Superose 6 10/300 GL column pre-equilibrated with buffer B. Peak fractions were pooled and concentrated to approximately 4.0 mg/mL using a 100-kDa molecular-weight-cutoff centrifugal filter (Millipore). For peptide-bound samples, Vulnusin or Do6a was added to a final concentration of 1 mM immediately before plunge-freezing, which total process takes approximately 8-10 seconds.

### Cryo-EM grid preparation and data collection

A 4 µl aliquot of freshly prepared sample was applied to glow-discharged Quantifoil R1.2/1.3 300 mesh Au holey carbon grids. The grids were blotted for 3 s with a blot force of 0 at 95 % humidity at 8 ℃. The grids were plunge-frozen in liquid ethane cooled by liquid nitrogen using a Vitrobot Mark IV.

Cryo-EM data were collected on a Titan Krios microscope operated at 300 kV and equipped with a Gatan K3 camera and an energy filter. For PPK^apo^, movies were collected in super-resolution mode with a physical pixel size of 0.83 Å per pixel and a nominal defocus range of −0.8 to −2.0 µm. For PPK^Vul^ and PPK^Do6a^, movies were recorded in super-resolution mode with a physical pixel size of 1.06 Å per pixel and a nominal defocus range of −1.0 to −2.0 µm. The total electron dose was approximately 50 e^-^/Å^2^, with a dose rate of ∼19 e^-^/pixel/s.

### Cryo-EM data processing

All data processing was performed in CryoSPARC unless otherwise mentioned^40^. Movies were gain-normalized and motion-corrected with 2x binning, followed by contrast transfer function (CTF) estimation. Micrographs with CTF fit resolution better than 4.5 Å were retained. C1 symmetry was used throughout processing, and final map resolutions were determined using the gold-standard Fourier shell correlation (FSC) criterion of 0.143^41^.

For the PPK^apo^ dataset, particles from an initial set of 1,131 micrographs were used to generate ab initio reconstructions. Heterogeneous refinement was used to remove junk particles, and the retained particles underwent non-uniform (NU) refinement to generate a reference map. Subsequently, 5,556,046 particles were picked from 16,931 micrographs using the blob picker. Fourfold-binned particles were subjected to two-dimensional (2D) classification. After excluding empty picks and junk classes, 1,733,392 particles were retained, and selected 2D class averages were used as templates for further particle picking. Following two rounds of 2D classification, selected particles from blob and template picking were combined, and duplicates were removed. The resulting particle set was further cleaned by heterogeneous refinement using an ab initio model. Particles were then re-extracted without binning and subjected to multiple rounds of heterogeneous refinement, followed by NU refinement and 3D classification. Particles from two selected classes underwent further NU refinement, yielding a final map at 2.8 Å resolution (Extended Data Fig. 2).

The PPK^Vul^ dataset was processed similarly. After combining particles from auto-picking, template picking and Topaz picking^42^ and removing duplicates, 3,252,285 particles from 5,670 micrographs were retained. The final PPK^apo^ map served as the initial reference for heterogeneous refinement. Selected particles underwent NU refinement and 3D classification. Particles from two selected classes were subjected to further NU refinement and local CTF refinement, yielding a final map at 2.9 Å resolution (Extended Data Fig. 3).

For the Do6a-bound dataset, particles from auto-picking, template picking and Topaz picking were combined and deduplicated, yielding 836,666 particles from 4,299 micrographs. The final Vulnusin-bound map served as the initial reference for heterogeneous refinement, after which 289,635 particles were selected for NU refinement and 3D classification. Further rounds of heterogeneous refinement, NU refinement and 3D classification yielded 133,643 particles and a 3.2 Å map, which were used as seed particles and a reference map, respectively. The initial set of 836,666 particles was automatically divided into eight groups, each of which underwent multiple rounds of seed-facilitated heterogeneous refinement. Selected particles were further processed by NU refinement and 3D classification. Particles from two selected classes underwent additional NU refinement and local CTF refinement, yielding a final map at 3.2 Å resolution (Extended Data Fig. 4).

### Model building and refinement

The AlphaFold-predicted models of PPK1 and PPK26^43^ were initially fitted into the cryo-EM maps using ChimeraX^44^ and adjusted manually in Coot^45^. The model was refined in real space against the sharpened maps from Cryosparc with Phenix (1.20.1 4487). Maps postprocessed with EMReady^46^ were only used for figure illumination. Channel pore radius was calculated using HOLE^47^. Electrostatic potential was calculated with APBS/PDB2PQR^48,49^. Figures were generated using ChimeraX^44^ and PyMOL (Schrodinger, LLC. 2010. The PyMOL Molecular Graphics System, Version 3.16).

## Data and materials availability

The cryo-EM maps of PPK1/PPK26 in the apo state, or in complex with Vulnusin or Do6a have been deposited in the Electron Microscopy Data Bank (EMDB) under the accession numbers EMD-85980, EMD-85969, and EMD-85968, respectively. Their atomic coordinates have been deposited in the Protein Data Bank (PDB) under the accession numbers 49MM, 49LN, and 49LM.

## Acknowledgments

We thank Chenhui Wang, Yan Zou, Jie Yu for helpful discussion. We thank the Cryo-Electron Microscopy Center at the Interdisciplinary Research Center on Biology and Chemistry, Shanghai Institute of Organic Chemistry and the ShanghaiTech Cryo-EM Imaging Facility for their help in data collection. This work was supported by the National Natural Science Foundation of China grant (32471016 to J.G.).

## Author contributions

D.X. performed molecular biology, biochemistry and cryo-EM sample preparation. D.X. and J.G. conducted cryo-EM data processing, model building and structural analysis. Q.J. performed electrophysiological experiments. J.G. wrote the manuscript with inputs from all authors.

## Competing financial interests

The authors declare no competing interests.

## Materials & Correspondence

Correspondence and requests for materials should be addressed to Jingpeng Ge.

## Notes

### Competing Interest Statement

The authors have declared no competing interest.

## References

1 Julius, D. & Basbaum, A. I. Molecular mechanisms of nociception. Nature 413, 203–210 (2001). 10.1038/35093019

2 Woolf, C. J. & Ma, Q. Nociceptors--noxious stimulus detectors. Neuron 55, 353–364 (2007). 10.1016/j.neuron.2007.07.016

3 Dubin, A. E. & Patapoutian, A. Nociceptors: the sensors of the pain pathway. J Clin Invest 120, 3760–3772 (2010). 10.1172/JCI42843

4 Hill, R. Z. & Bautista, D. M. Getting in Touch with Mechanical Pain Mechanisms. Trends Neurosci 43, 311–325 (2020). 10.1016/j.tins.2020.03.004

5 Chuang, H. H. et al. Bradykinin and nerve growth factor release the capsaicin receptor from PtdIns(4,5)P2-mediated inhibition. Nature 411, 957–962 (2001). 10.1038/35082088

6 Basbaum, A. I., Bautista, D. M., Scherrer, G. & Julius, D. Cellular and molecular mechanisms of pain. Cell 139, 267–284 (2009). 10.1016/j.cell.2009.09.028

7 Guo, Y. et al. Identification of the peptide Vulnusin, a wound signal that mediates mechanical-injury-induced nociception in Drosophila. Neuron 113, 3352–3362 e3355 (2025). 10.1016/j.neuron.2025.09.007

8 Canessa, C. M. et al. Amiloride-sensitive epithelial Na+ channel is made of three homologous subunits. Nature 367, 463–467 (1994). 10.1038/367463a0

9 Waldmann, R., Champigny, G., Bassilana, F., Heurteaux, C. & Lazdunski, M. A proton-gated cation channel involved in acid-sensing. Nature 386, 173–177 (1997). 10.1038/386173a0

10 O’Hagan, R., Chalfie, M. & Goodman, M. B. The MEC-4 DEG/ENaC channel of Caenorhabditis elegans touch receptor neurons transduces mechanical signals. Nat Neurosci 8, 43–50 (2005). 10.1038/nn1362

11 Tao, L. et al. Parallel Processing of Two Mechanosensory Modalities by a Single Neuron in C. elegans. Dev Cell 51, 617–631 e613 (2019). 10.1016/j.devcel.2019.10.008

12 Gorczyca, D. A. et al. Identification of Ppk26, a DEG/ENaC Channel Functioning with Ppk1 in a Mutually Dependent Manner to Guide Locomotion Behavior in Drosophila. Cell Rep 9, 1446–1458 (2014). 10.1016/j.celrep.2014.10.034

13 Cameron, P., Hiroi, M., Ngai, J. & Scott, K. The molecular basis for water taste in Drosophila. Nature 465, 91–95 (2010). 10.1038/nature09011

14 Liu, L. et al. Contribution of Drosophila DEG/ENaC genes to salt taste. Neuron 39, 133–146 (2003). 10.1016/s0896-6273(03)00394-5

15 Thistle, R., Cameron, P., Ghorayshi, A., Dennison, L. & Scott, K. Contact chemoreceptors mediate male-male repulsion and male-female attraction during Drosophila courtship. Cell 149, 1140–1151 (2012). 10.1016/j.cell.2012.03.045

16 Zhong, L., Hwang, R. Y. & Tracey, W. D. Pickpocket is a DEG/ENaC protein required for mechanical nociception in Drosophila larvae. Curr Biol 20, 429–434 (2010). 10.1016/j.cub.2009.12.057

17 Mauthner, S. E. et al. Balboa binds to pickpocket in vivo and is required for mechanical nociception in Drosophila larvae. Curr Biol 24, 2920–2925 (2014). 10.1016/j.cub.2014.10.038

18 Lingueglia, E., Champigny, G., Lazdunski, M. & Barbry, P. Cloning of the amiloride-sensitive FMRFamide peptide-gated sodium channel. Nature 378, 730–733 (1995). 10.1038/378730a0

19 Ainsley, J. A. et al. Enhanced locomotion caused by loss of the Drosophila DEG/ENaC protein Pickpocket1. Curr Biol 13, 1557–1563 (2003). 10.1016/s0960-9822(03)00596-7

20 Liu, Z. et al. Drosophila mechanical nociceptors preferentially sense localized poking. Elife 11 (2022). 10.7554/eLife.76574

21 Borjon, L. J. et al. Multiple mechanisms of action for an extremely painful venom. Curr Biol 35, 444–453 e444 (2025). 10.1016/j.cub.2024.11.070

22 Noreng, S., Bharadwaj, A., Posert, R., Yoshioka, C. & Baconguis, I. Structure of the human epithelial sodium channel by cryo-electron microscopy. Elife 7 (2018). 10.7554/eLife.39340

23 Jasti, J., Furukawa, H., Gonzales, E. B. & Gouaux, E. Structure of acid-sensing ion channel 1 at 1.9 A resolution and low pH. Nature 449, 316–323 (2007). 10.1038/nature06163

24 Kalienkova, V., Dandamudi, M., Paulino, C. & Lynagh, T. Structural basis for excitatory neuropeptide signaling. Nat Struct Mol Biol 31, 717–726 (2024). 10.1038/s41594-023-01198-y

25 Liu, F. et al. Structure and mechanism of a neuropeptide-activated channel in the ENaC/DEG superfamily. Nat Chem Biol 19, 1276–1285 (2023). 10.1038/s41589-023-01401-7

26 Yoder, N., Yoshioka, C. & Gouaux, E. Gating mechanisms of acid-sensing ion channels. Nature 555, 397–401 (2018). 10.1038/nature25782

27 Bruns, J. B. et al. Epithelial Na+ channels are fully activated by furin- and prostasin-dependent release of an inhibitory peptide from the gamma-subunit. J Biol Chem 282, 6153–6160 (2007). 10.1074/jbc.M610636200

28 Baconguis, I., Bohlen, C. J., Goehring, A., Julius, D. & Gouaux, E. X-ray structure of acid-sensing ion channel 1-snake toxin complex reveals open state of a Na(+)-selective channel. Cell 156, 717–729 (2014). 10.1016/j.cell.2014.01.011

29 Rook, M. L., Williamson, A., Lueck, J. D., Musgaard, M. & Maclean, D. M. beta11-12 linker isomerization governs acid-sensing ion channel desensitization and recovery. Elife 9 (2020). 10.7554/eLife.51111

30 Noreng, S., Posert, R., Bharadwaj, A., Houser, A. & Baconguis, I. Molecular principles of assembly, activation, and inhibition in epithelial sodium channel. Elife 9 (2020). 10.7554/eLife.59038

31 Hol, W. G., van Duijnen, P. T. & Berendsen, H. J. The alpha-helix dipole and the properties of proteins. Nature 273, 443–446 (1978). 10.1038/273443a0

32 Baconguis, I. & Gouaux, E. Structural plasticity and dynamic selectivity of acid-sensing ion channel-spider toxin complexes. Nature 489, 400–405 (2012). 10.1038/nature11375

33 Schmidt, A., Rossetti, G., Joussen, S. & Grunder, S. Diminazene Is a Slow Pore Blocker of Acid-Sensing Ion Channel 1a (ASIC1a). Mol Pharmacol 92, 665–675 (2017). 10.1124/mol.117.110064

34 Carattino, M. D. & Della Vecchia, M. C. Contribution of residues in second transmembrane domain of ASIC1a protein to ion selectivity. J Biol Chem 287, 12927–12934 (2012). 10.1074/jbc.M111.329284

35 Patneau, D. K., Mayer, M. L., Jane, D. E. & Watkins, J. C. Activation and desensitization of AMPA/kainate receptors by novel derivatives of willardiine. J Neurosci 12, 595–606 (1992). 10.1523/JNEUROSCI.12-02-00595.1992

36 Jin, R., Banke, T. G., Mayer, M. L., Traynelis, S. F. & Gouaux, E. Structural basis for partial agonist action at ionotropic glutamate receptors. Nat Neurosci 6, 803–810 (2003). 10.1038/nn1091

37 Newton, T. P. et al. Pre-activation and gating pathway of AMPA receptors revealed by full and partial agonists. Nat Struct Mol Biol 33, 1491–1503 (2026). 10.1038/s41594-026-01882-9

38 Jin, P. et al. A heterotrimeric DEG/ENaC channel with a single peptide binding site gated by the endogenous wound signal Vulnusin. Nat Commun 17 (2026). 10.1038/s41467-026-78780-7

39 Goehring, A. et al. Screening and large-scale expression of membrane proteins in mammalian cells for structural studies. Nat Protoc 9, 2574–2585 (2014). 10.1038/nprot.2014.173

40 Punjani, A., Rubinstein, J. L., Fleet, D. J. & Brubaker, M. A. cryoSPARC: algorithms for rapid unsupervised cryo-EM structure determination. Nat Methods 14, 290–296 (2017). 10.1038/nmeth.4169

41 Rosenthal, P. B. & Henderson, R. Optimal determination of particle orientation, absolute hand, and contrast loss in single-particle electron cryomicroscopy. J Mol Biol 333, 721–745 (2003). 10.1016/j.jmb.2003.07.013

42 Bepler, T. et al. Positive-unlabeled convolutional neural networks for particle picking in cryo-electron micrographs. Nat Methods 16, 1153–1160 (2019). 10.1038/s41592-019-0575-8

43 Jumper, J. et al. Highly accurate protein structure prediction with AlphaFold. Nature 596, 583–589 (2021). 10.1038/s41586-021-03819-2

44 Pettersen, E. F. et al. UCSF ChimeraX: Structure visualization for researchers, educators, and developers. Protein Sci 30, 70–82 (2021). 10.1002/pro.3943

45 Emsley, P., Lohkamp, B., Scott, W. G. & Cowtan, K. Features and development of Coot. Acta Crystallogr D Biol Crystallogr 66, 486–501 (2010). 10.1107/S0907444910007493

46 He, J., Li, T. & Huang, S. Y. Improvement of cryo-EM maps by simultaneous local and non-local deep learning. Nat Commun 14, 3217 (2023). 10.1038/s41467-023-39031-1

47 Smart, O. S., Neduvelil, J. G., Wang, X., Wallace, B. A. & Sansom, M. S. HOLE: a program for the analysis of the pore dimensions of ion channel structural models. J Mol Graph 14, 354–360, 376 (1996). 10.1016/s0263-7855(97)00009-x

48 Baker, N. A., Sept, D., Joseph, S., Holst, M. J. & McCammon, J. A. Electrostatics of nanosystems: application to microtubules and the ribosome. Proc Natl Acad Sci U S A 98, 10037–10041 (2001). 10.1073/pnas.181342398

49 Dolinsky, T. J., Nielsen, J. E., McCammon, J. A. & Baker, N. A. PDB2PQR: an automated pipeline for the setup of Poisson-Boltzmann electrostatics calculations. Nucleic Acids Res 32, W665–667 (2004). 10.1093/nar/gkh381

