## Supplemental Information for "Activation and desensitization of the nociceptive Pickpocket channel by wound signal and velvet-ant toxin"

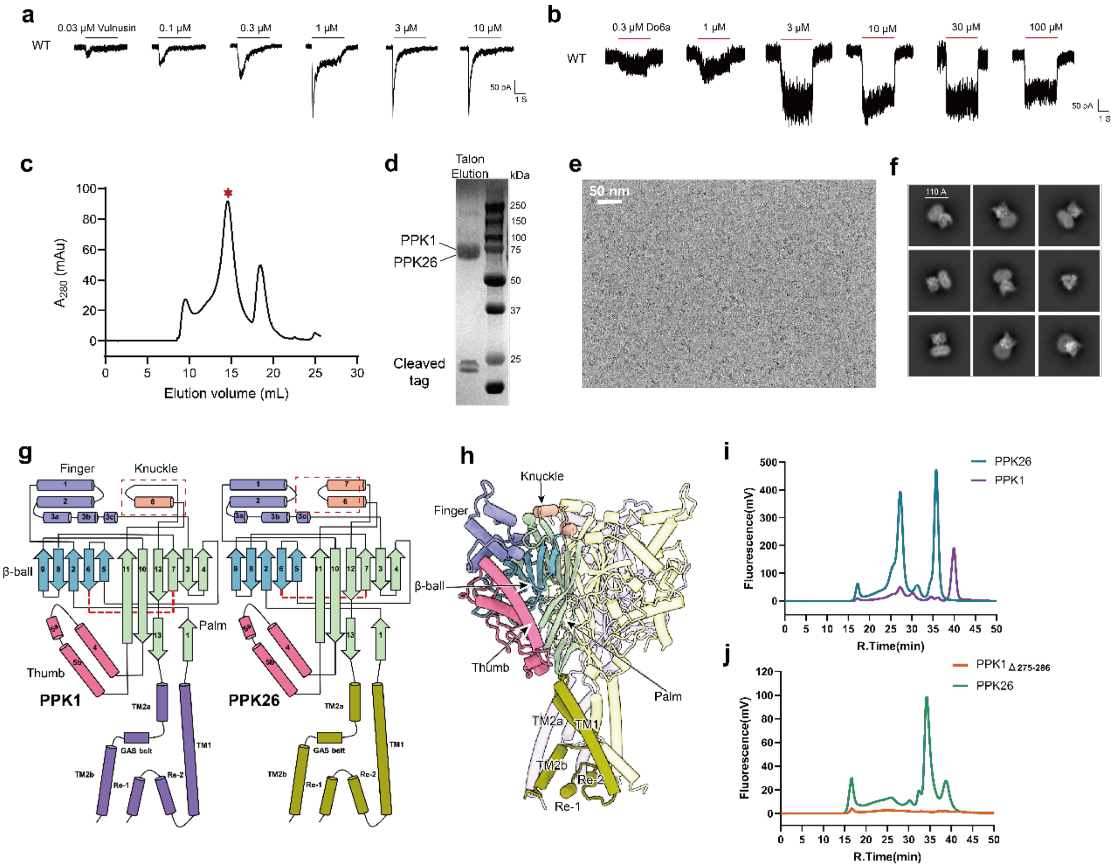


**Extended Data Figure 1. Electrophysiological and structural characterization of PPK1/PPK26.** **a, b,** Representative whole-cell currents from Sf9 cells expressing wild-type PPK1 and PPK26 during application of Vulnusin (**a**) or Do6a (**b**). The gray bars in (**a**) and red bars in (**b**) indicate peptide duration. **c,d,** Size exclusion chromatography profile (**c**) and SDS-PAGE analysis (**d**) of PPK1/PPK26. The red asterisk marks the main elution peak. Bands for target protein and cleaved tags are labelled. **e,f,** Representative cryo-EM micrograph (**e**) and 2D class averages (**f**). **g,** Secondary-structure topology diagrams of PPK1 (left) and PPK26 (right). Cylinders and arrows denote α-helices and β-strands, respectively. Red dashed boxes highlight the knuckle and β6–β7 loop. The finger, knuckle, β-ball, thumb and palm regions are shown in lavender, salmon, teal blue, rose pink and light green, respectively. The PPK1 and PPK26 transmembrane regions are shown in purple and olive, respectively. **h,** Cartoon representation of PPK1/PPK26, with domains colored as in **g**. **i,j,** Fluorescence-detection size-exclusion chromatography (FSEC) profiles of coexpressed WT PPK1 and PPK26 (**i**), or PPK1(Δ275–286) and WT PPK26 (j). Traces show the fluorescence signals from each subunit.

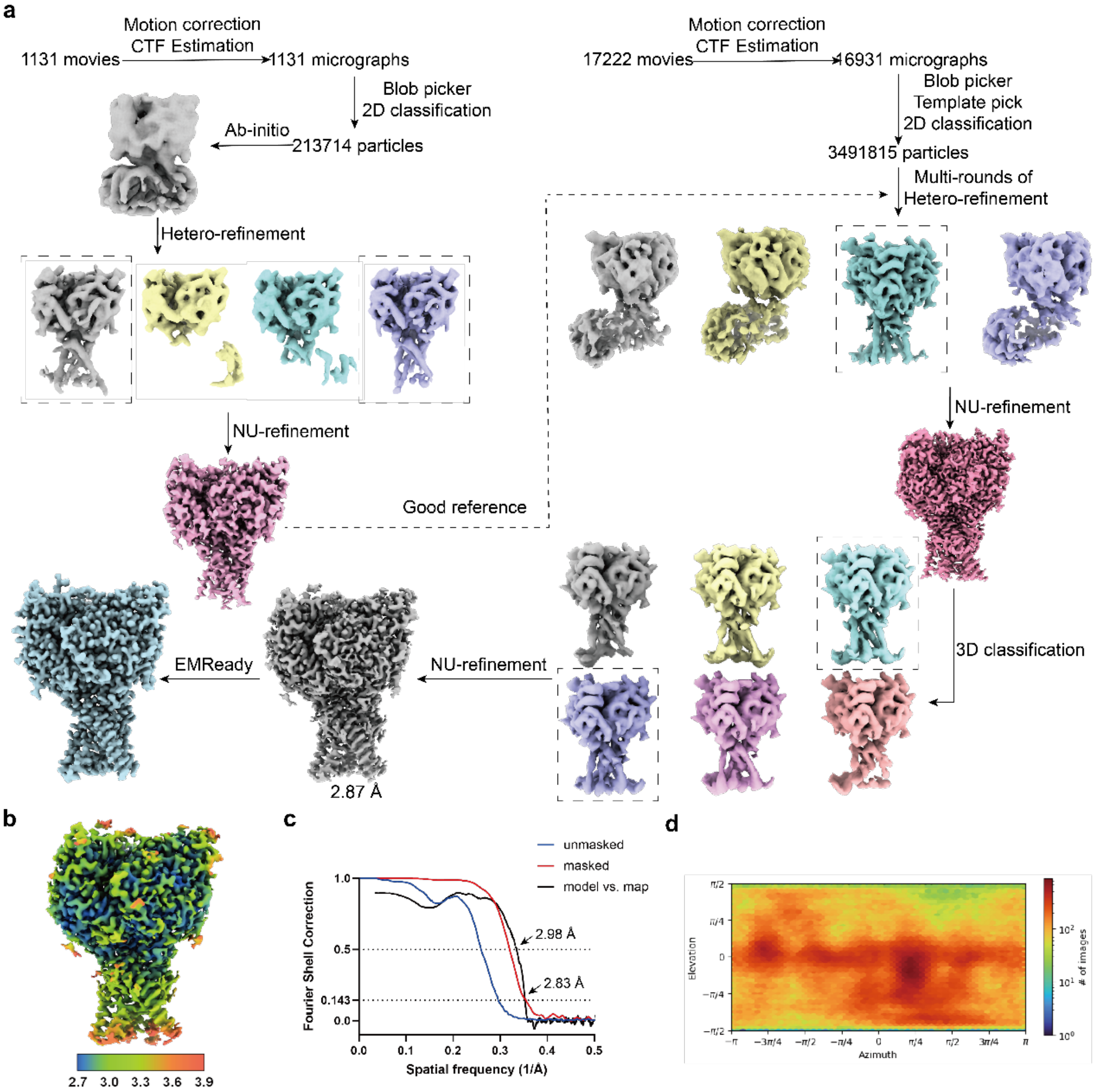



**Extended Data Figure 2. Cryo-EM data processing of apo PPK1/PPK26. a,** Data-processing workflow for $PPK^{apo}$. An initial subset of 213,714 particles was used to generate a reference map by ab initio reconstruction and refinement. After particle picking, two-dimensional classification and duplicate removal, 3,491,815 particles from 16,931 micrographs were retained for heterogeneous refinement. Following non-uniform (NU) refinement and three-dimensional (3D) classification, particles from two selected classes underwent final NU refinement, yielding a reconstruction at 2.8 Å resolution. **b,** Reconstruction colored by local resolution (2.7–3.9 Å). **c,** Fourier shell correlation (FSC) curves for unmasked half-maps, masked half-maps and the model–map comparison, shown in blue, red and black, respectively. Dotted lines indicate FSC values of 0.143 and 0.5. **d,** Particle angular distribution, colored by the number of particle images.

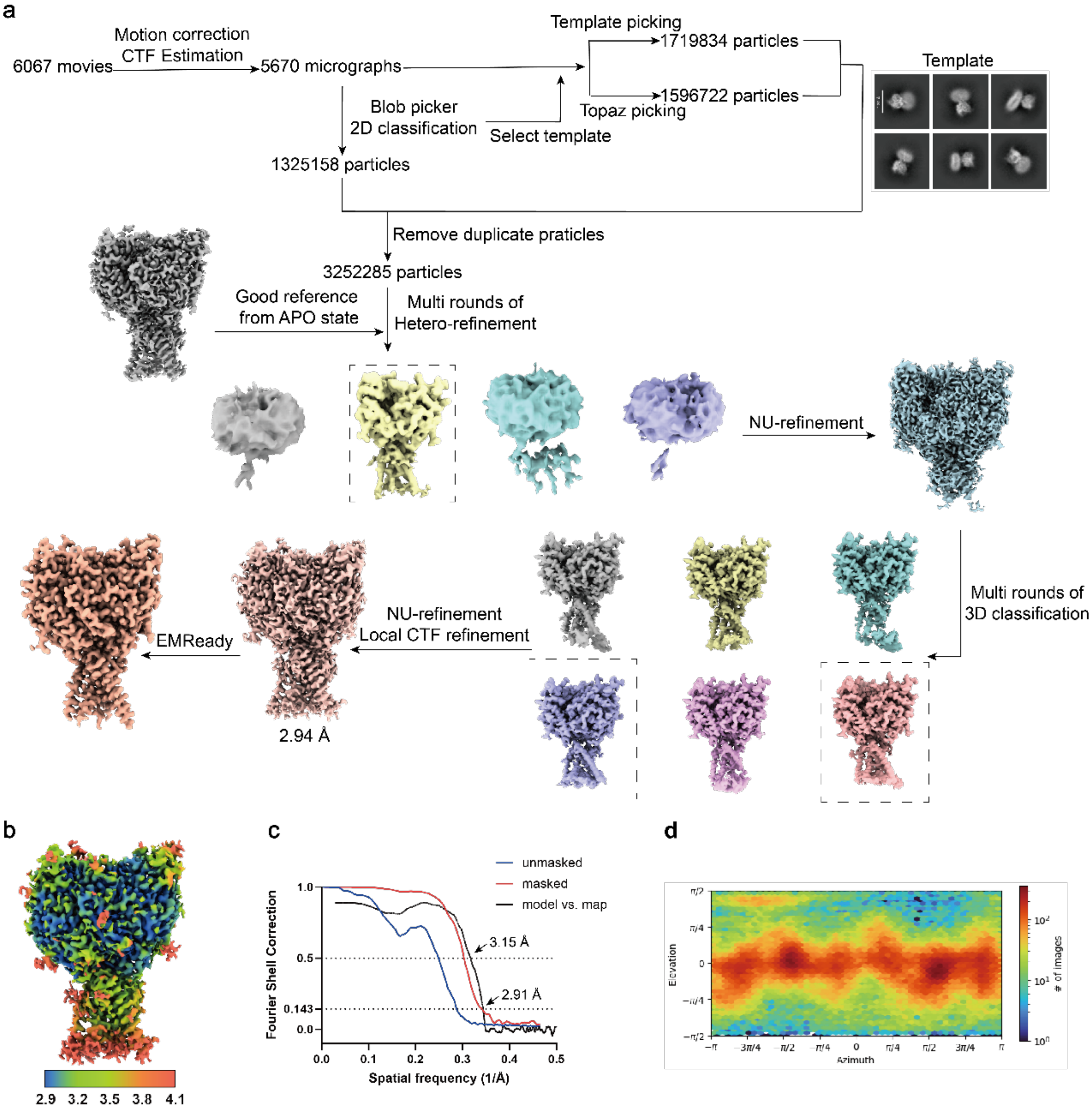



**Extended Data Figure 3. Cryo-EM data processing of $PPK^{Vul}$. a,** Cryo-EM data processing workflow for $PPK^{Vul}$. After motion correction, CTF estimation, particle picking, 2D classification and duplicate removal, 3,252,285 particles from 5,670 micrographs were retained for heterogeneous refinement using the final $PPK^{apo}$ map as the initial reference. Following non-uniform (NU) refinement and 3D classification, particles from two selected classes underwent further NU refinement and local CTF refinement, yielding a final reconstruction at 2.9 Å resolution. **b,** Cryo-EM map of $PPK^{Vul}$, colored by local resolution (2.9-4.1 Å). **c,** FSC curves for 3D refinement of $PPK^{Vul}$. **d,** Particle Angular distribution of $PPK^{Vul}$.

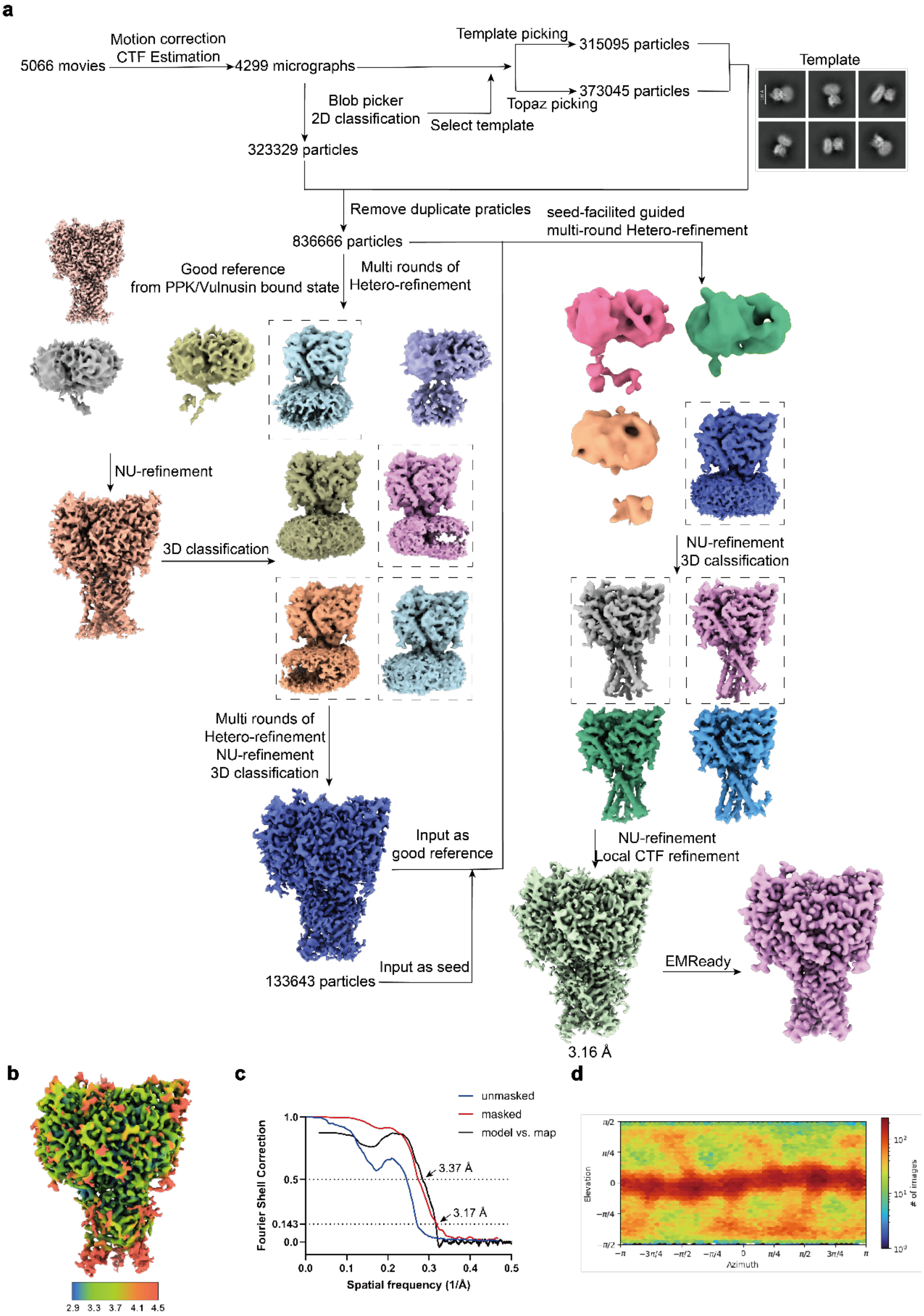



**Extended Data Figure 4. Cryo-EM data processing of $PPK^{Do6a}$. a,** Cryo-EM data processing workflow for $PPK^{Do6a}$. After particle picking, 2D classification and duplicate removal, 836,666 particles from 4,299 micrographs were retained. Heterogeneous refinement using the $PPK^{Vul}$ map as the initial reference, followed by iterative refinement and 3D classification, yielded 133,643 seed particles and a 3.23 Å reference map. The seed particles and reference map were used to guide heterogeneous refinement of eight subsets of the original particle pool. After non-uniform (NU) refinement and 3D classification, particles from two selected classes underwent final NU refinement and local CTF refinement, yielding a 3.2 Å reconstruction. **b,** Local resolution map of $PPK^{Do6a}$, colored according to the estimated value ranging from 2.9–4.5 Å. **c,** FSC curves for the 3D reconstruction of $PPK^{Do6a}$. **d,** Particle Angular distribution of $PPK^{Do6a}$.

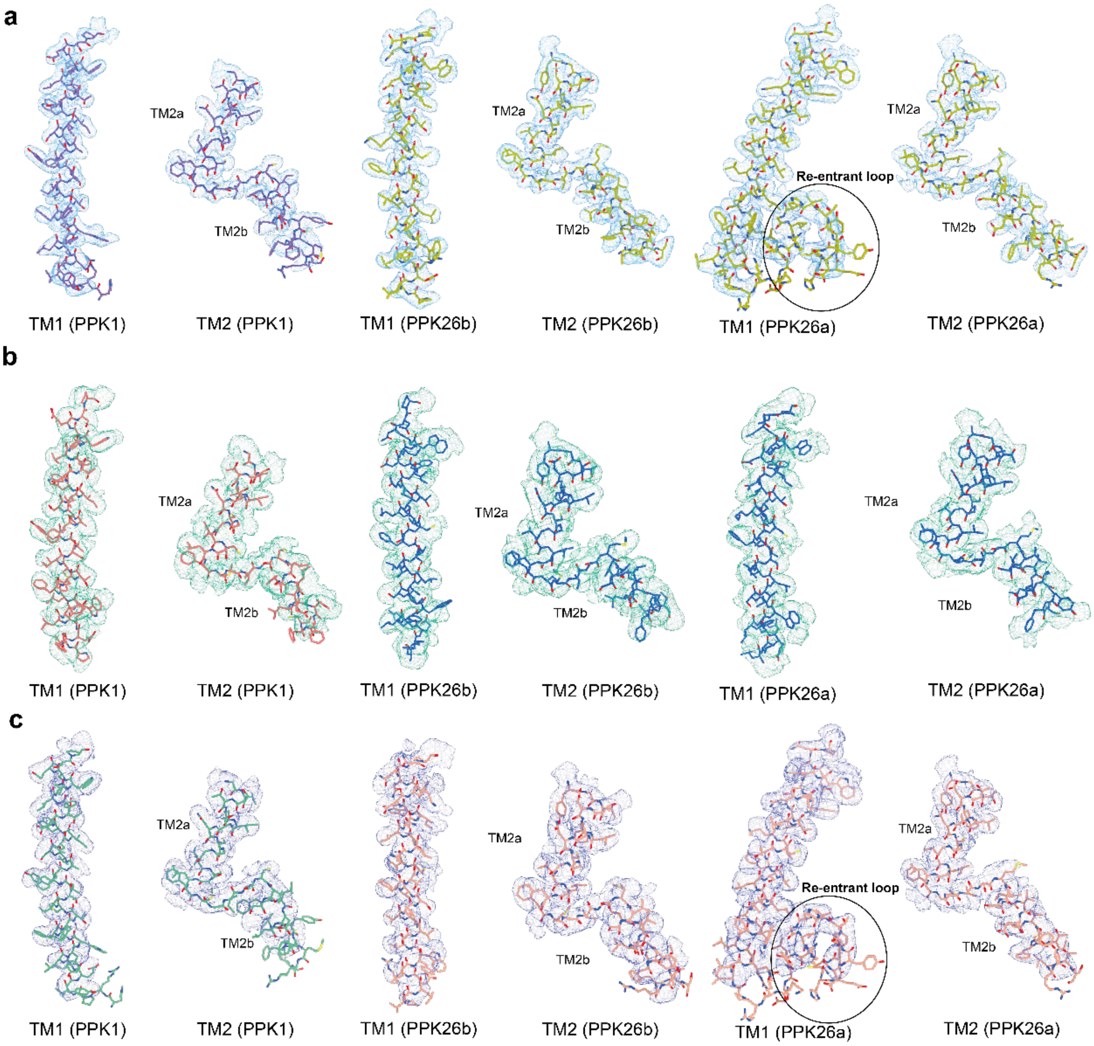


**Extended Data Figure 5. Cryo-EM densities of the transmembrane regions of PPK1/PPK26. a-c,** Atomic models shown as sticks within cryo-EM density meshes for $PPK^{apo}$ (**a**), $PPK^{Vul}$ (**b**) and $PPK^{Do6a}$ (**c**). Each row shows TM1–TM2 pairs from PPK1, PPK26b and PPK26a, from left to right. TM2a and TM2b are labelled. The PPK1 and PPK26 models are shown in purple and olive (**a**), coral pink and blue (**b**), and green and salmon (**c**), respectively. Black circles highlight the resolved pre-TM1 re-entrant loop of PPK26a in $PPK^{apo}$ and $PPK^{Do6a}$ (**a,c**).

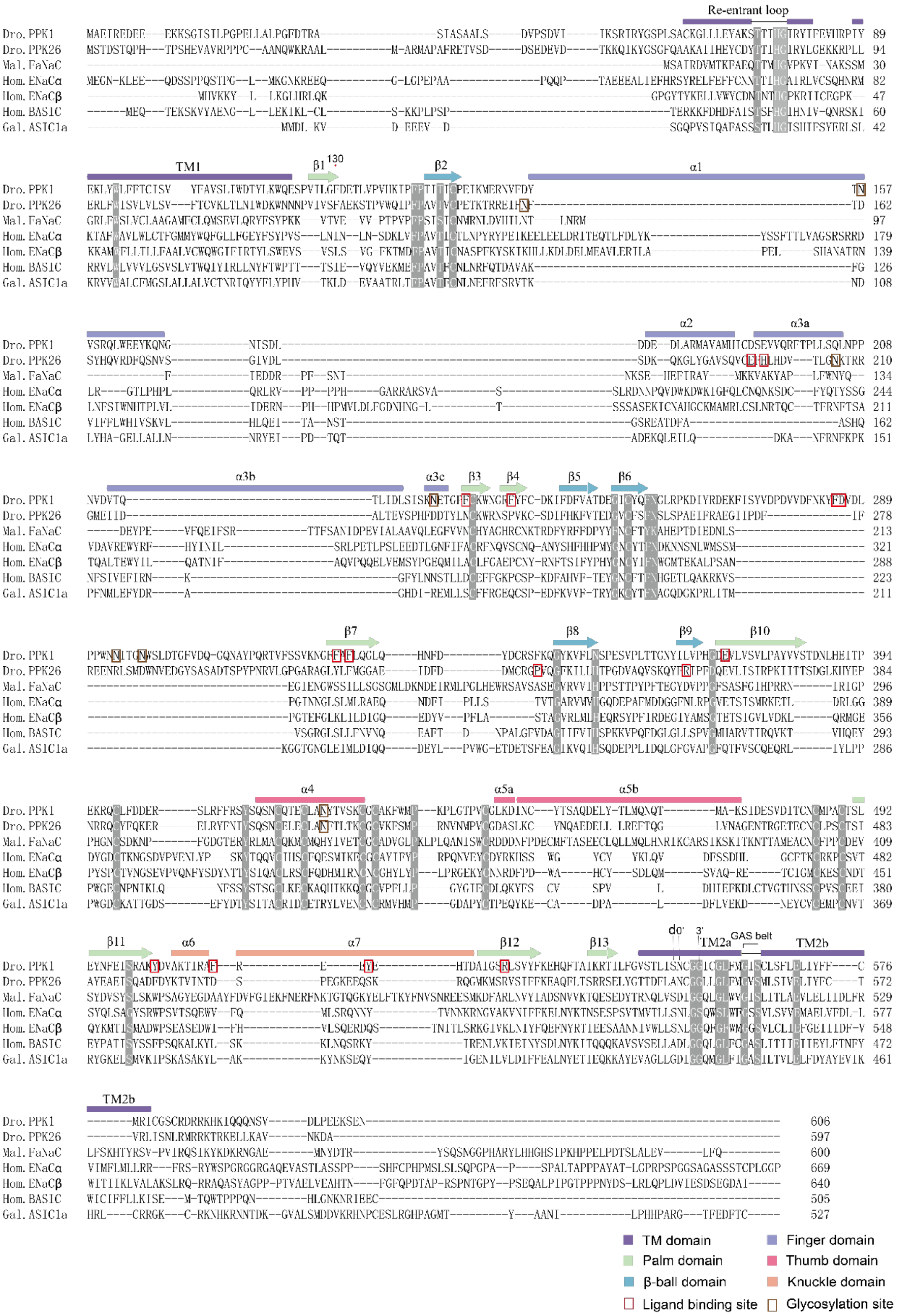



**Extended Data Figure 6. Sequence alignment of PPK1 and PPK26 with representative DEG/ENaC family members.** Alignment of *Drosophila* PPK1 and PPK26 with FaNaC, human ENaCα, ENaCβ and BASIC, and chicken ASIC1a. Bars and arrows above the alignment denote α-helices and β-strands, respectively, and are colored by structural region as indicated in the key. TM1, TM2a, TM2b, the pre-TM1 re-entrant loop and the GAS belt are labelled. Red and brown boxes mark ligand-binding residues and glycosylation sites, respectively.

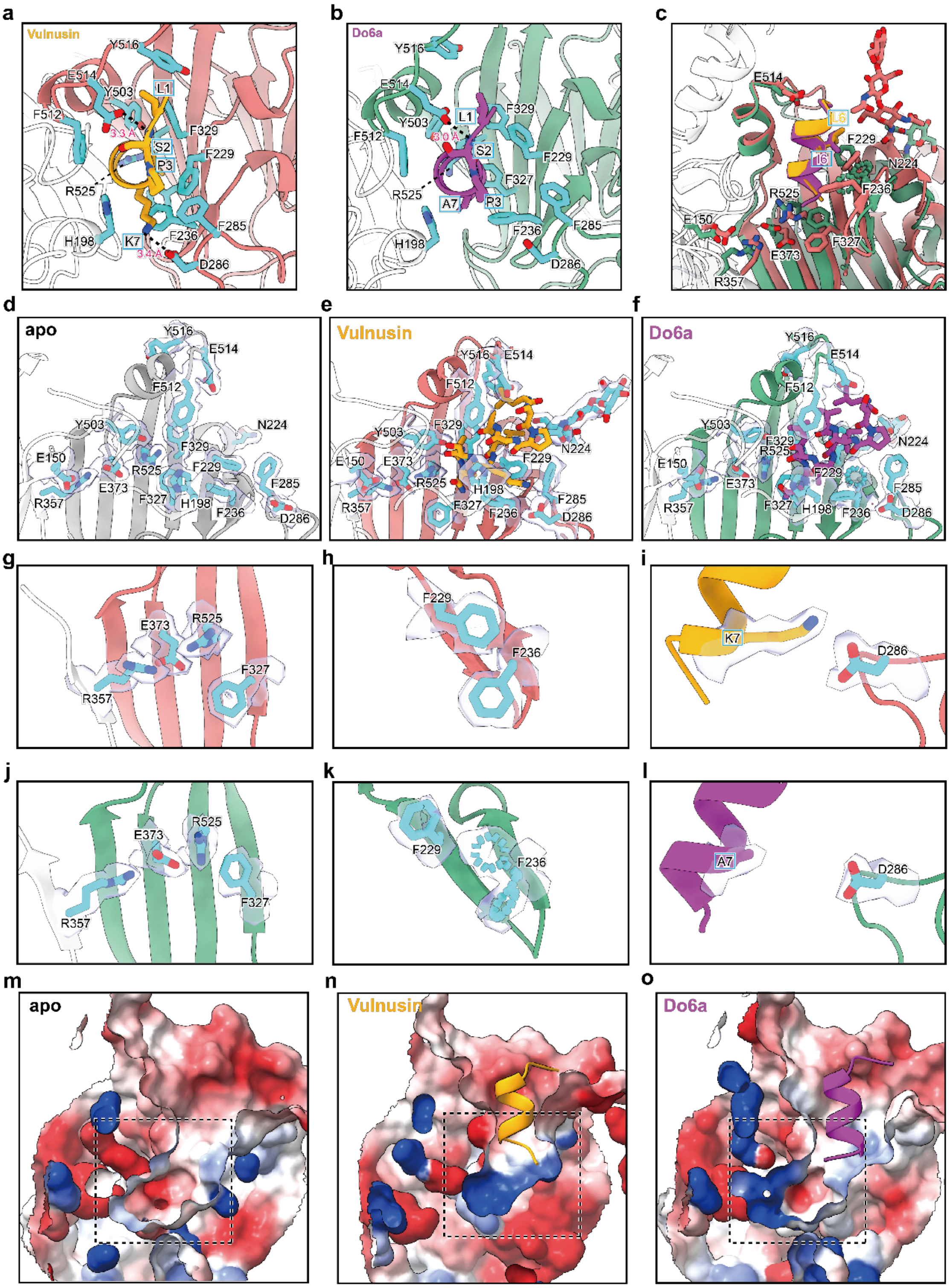



**Extended Data Figure 7. Peptide-specific interactions of Vulnusin and Do6a with PPK1/PPK26. a-b,** The binding of Vulnusin (**a**) and Do6a (**b**). Aromatic residues surround each peptide are shown. Vulnusin K7’ is shown in (**a**). The K7’-D286 interaction is not observed in $PPK^{Do6a}$ (**b**). The channel is shown in coral pink in the

$PPK^{Vul}$ and green $PPK^{Do6a}$. Selected residues are shown in cyan. Selected contact distances are annotated in magenta (Å). **c**, Superposition of the ligand-binding pockets in the $PPK^{Vul}$ (coral pink) and $PPK^{Do6a}$ (green), with Vulnusin in orange and Do6a in purple. **d–f,** Cryo-EM densities and fitted models of the binding pocket $PPK^{apo}$ (**d**), $PPK^{Vul}$ (**e**) and $PPK^{Do6a}$ (**f**). Cryo-EM densities around selected side chains and glycan residues are shown. **g–l,** Cryo-EM densities of selected residues in the $PPK^{Vul}$ and $PPK^{Do6a}$ in specific ligand recognition. **m–o,** Electrostatic surface representations of the apo (**m**), Vulnusin-bound (**n**) and Do6a-bound (**o**) pockets. Red and blue indicate negative and positive electrostatic potential, respectively, and white indicates near-neutral potential. Dashed boxes outline the lower-pocket region.

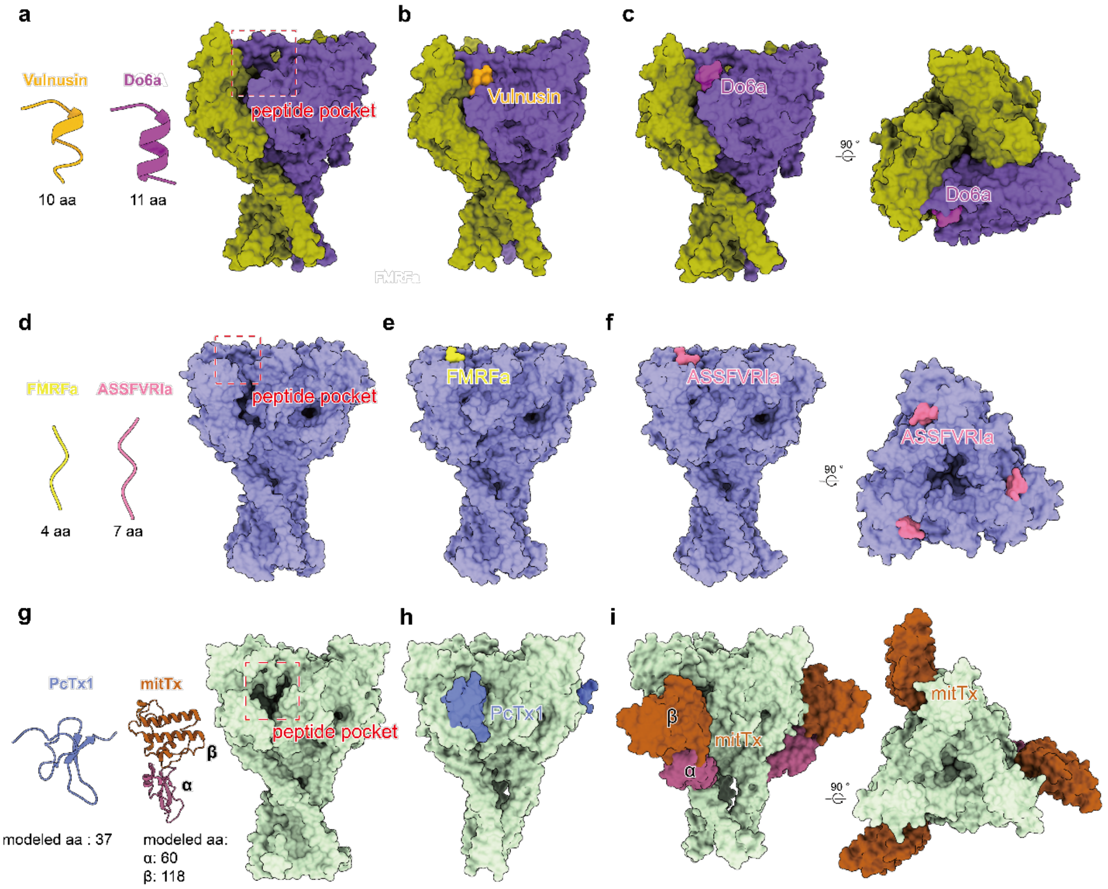


**Extended Data Figure 8. Comparison of peptide-binding sites across DEG/ENaC family.** **a–c,** Surface representations of $PPK^{apo}$ (**a**), $PPK^{Vul}$ (**b**) and $PPK^{Do6a}$ (**c**). PPK1 and PPK26 are shown in purple and olive, respectively; Vulnusin and Do6a are shown in orange and purple. **d–f,** *Malacoceros fuliginosus* FaNaC1 in the apo (**d,** PDB 8ON8), FMRFamide-bound (**e**, PDB 8ON7) and ASSFVRIamide-bound (**f**; PDB 8ON9) states. FaNaC1 is shown in lavender, with FMRFamide and ASSFVRIamide shown in yellow and rose pink, respectively. **g–i,** cASIC1a in the apo (**g,** PDB 6VTL), PcTx1-bound (**h**, PDB 4FZ0) and MitTx-bound (**i**, PDB 4NTW) states. cASIC1a is shown in pale green, PcTx1 in blue, and the MitTx α and β subunits in magenta and orange-brown, respectively. Isolated peptides and toxins are shown as cartoons on the left. Dashed boxes mark the pocket regions highlighted for comparison.

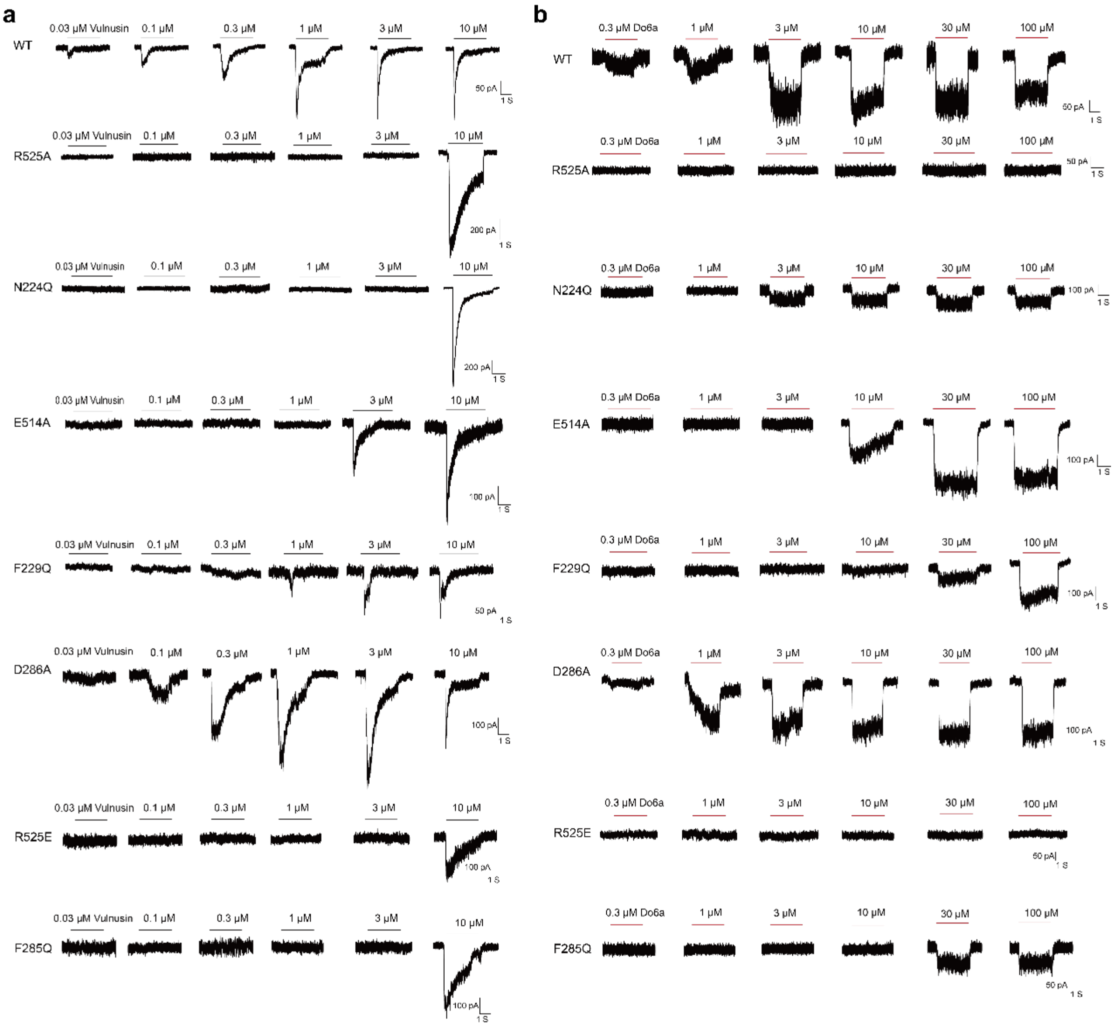


**Extended Data Figure 9. Peptide-evoked currents in PPK1 pocket mutants. a-b,** Representative whole-cell currents evoked by Vulnusin (**a**) or Do6a (**b**) in Sf9 cells coexpressing WT PPK26 with WT PPK1 or the indicated PPK1 mutant. Peptide concentrations are indicated above the traces. Grey bars in a and red bars in b indicate peptide application. Current scale bars are shown for each row. Traces are representative of recordings from at least three cells.

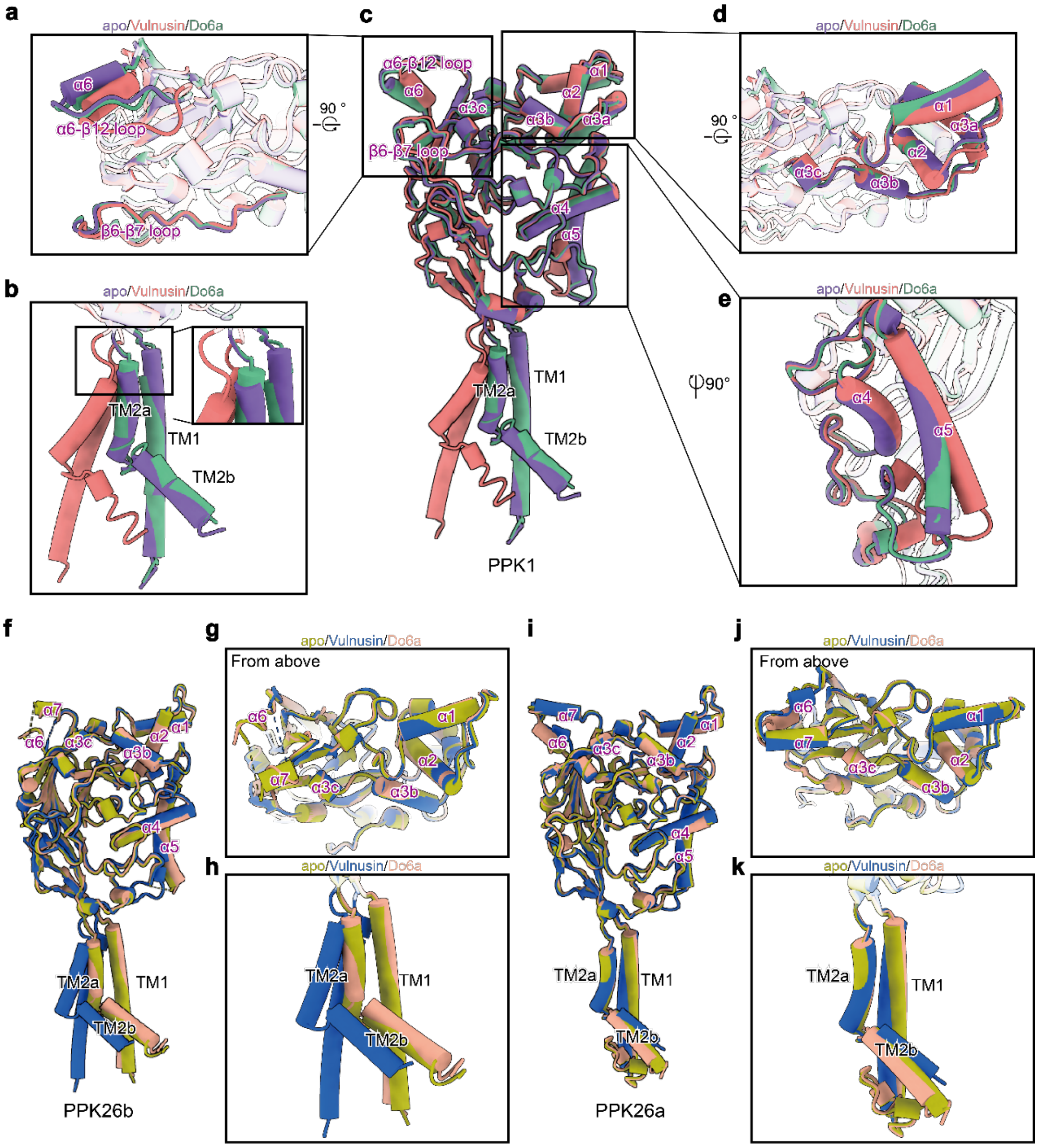



**Extended Data Figure 10. Subunit comparisons of PPK1/PPK26 subunits in apo and peptide-bound states. a–e,** Superposition of PPK1 from $PPK^{apo}$, $PPK^{Vul}$ and $PPK^{Do6a}$, shown in purple, coral pink and green, respectively. The overall view (**c**) is accompanied by close-ups of α6 and the α6–β12 and β6–β7 loops (**a**), the transmembrane region (**b**), finger helices α1, α2 and α3a–α3b (**d**), and thumb helices α4 and α5 (**e**). Boxes in **c** mark the regions enlarged in **a,d,e**, with viewing rotations indicated by 90° symbols. The inset in **b** enlarges the boxed transmembrane region. **f–k,** Superpositions of PPK26b (**f–h**) and PPK26a (**i–k**) from $PPK^{apo}$, $PPK^{Vul}$ and $PPK^{Do6a}$, shown in olive, blue and salmon, respectively. Overall views (**f,i**), extracellular views of the ECDs (**g,j**) and enlarged transmembrane views (**h,k**) are shown.

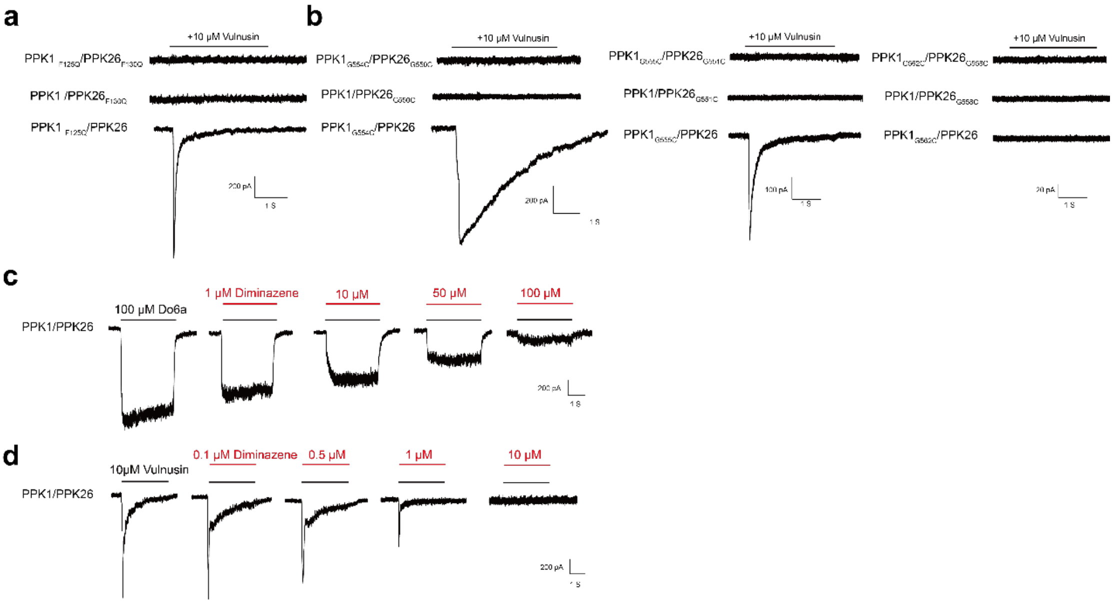


**Extended Data Figure 11. Functional analysis of the lower palm and transmembrane pore of PPK1/PPK26. a,** Representative whole-cell currents evoked by 10 μM Vulnusin in channels carrying F125Q (PPK1), F130Q (PPK26), or both substitutions. **b**, Representative currents evoked by 10 μM Vulnusin in channels carrying cysteine substitutions at conserved pore glycines. Columns show substitutions at G554/G550, G555/G551 and G562/G558, from left to right, in PPK1/PPK26 order. In **a,b,** rows show substitutions in both subunit types (top), PPK26 alone (middle) or PPK1 alone (bottom); unmodified subunits are WT. **c,d,** Representative currents from WT PPK1/PPK26 evoked by 100 μM Do6a (**c**) or 10 μM Vulnusin (**d**), without diminazene (leftmost trace) or with diminazene at the indicated concentrations. Black and red bars indicate peptide and diminazene application, respectively.

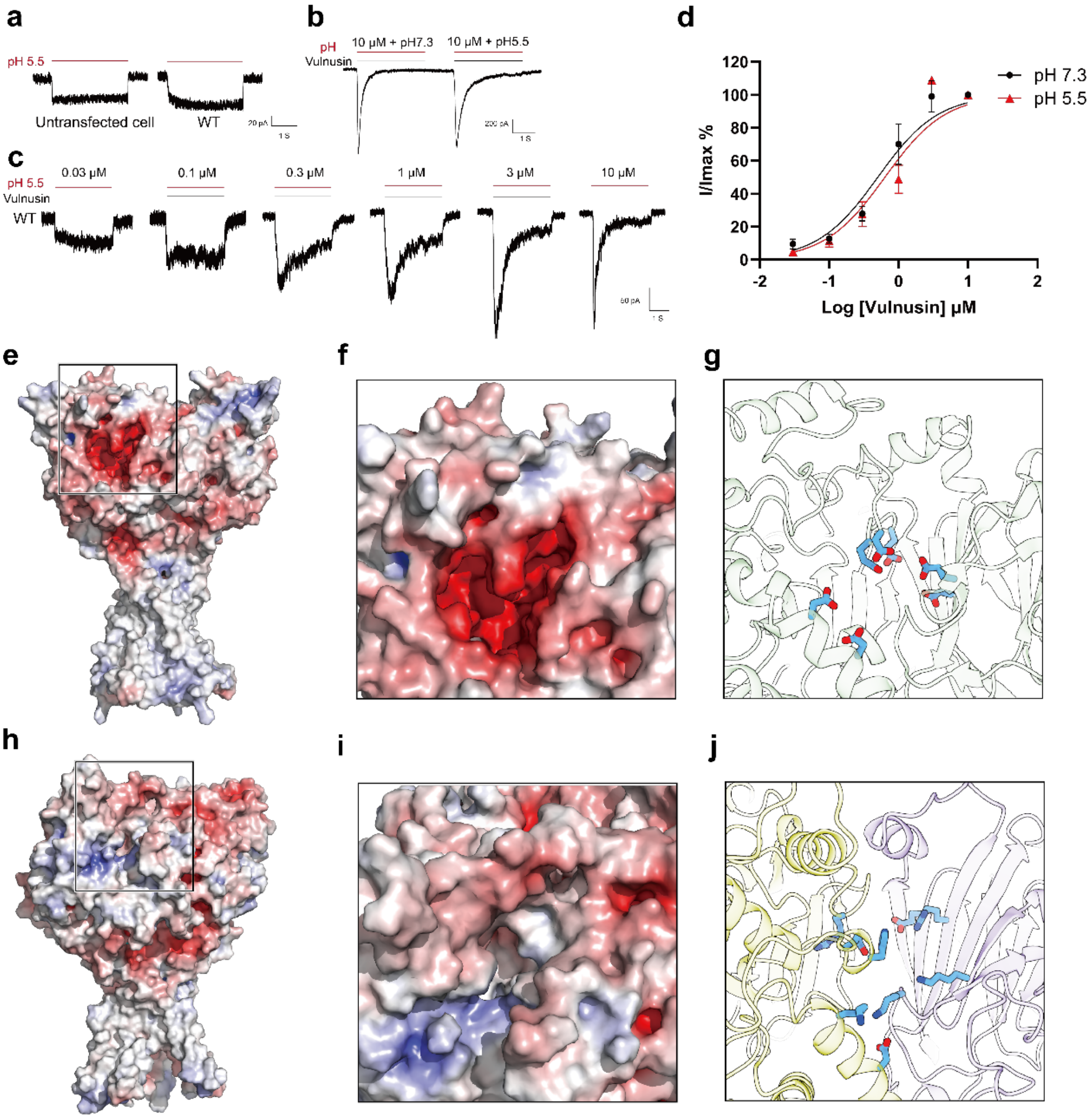


**Extended Data Figure 12.** pH-independent activation and pocket electrostatics. **a,** Representative currents elicited by extracellular acidification to pH 5.5 in untransfected Sf9 cells and cells coexpressing PPK1 and PPK26. **b,c,** Representative currents from PPK1/PPK26 evoked by 10 μM Vulnusin at pH 7.3 and 5.5 (**b**) or by the indicated Vulnusin concentrations at pH 5.5 (**c**). Red and grey bars indicate application of the specified extracellular pH and Vulnusin, respectively. **d,** Normalized Vulnusin concentration–response curves at pH 7.3 (black circles) and pH 5.5 (red triangles), after subtraction of the acid-evoked background current. Data are mean ± s.e.m.; $n \geq 3$ cells. **e–j,** Comparison of the cASIC1 acidic pocket (**e–g,** PDB 6AVE) and the corresponding $PPK^{apo}$ peptide-binding pocket (**h–j**). **e,h,** Electrostatic surface representations, with boxed regions enlarged in **f,i**, respectively. Negative, near-neutral and positive electrostatic potentials are shown in red, white and blue, respectively. **g,j,** Ribbon views highlighting acidic side chains in the cASIC1 β6–β7 loop (g) and the corresponding PPK26b β7–β8 loop (**j**). Selected side chains are shown as sticks with carbon atoms coloured in cyan.

### Table 1 | Cryo-EM data collection, refinement and validation statistics

| | APO (EMD-85980), (PDB 49MM) | Vulnusin (EMD-85969), (PDB 49LN) | Do6a (EMD-85968), (PDB 49LM) |
| --- | --- | --- | --- |
| **Data collection and processing** | | | |
| Magnification | ×105,000 | ×81,000 | ×81,000 |
| Voltage (kV) | 300 | 300 | 300 |
| Electron exposure ($e^-/Å^2$) | 50 | 50 | 50 |
| Defocus range (μm) | -0.8 to -2.0 | -1.0 to -2.0 | -1.0 to -2.0 |
| Pixel size (Å) | 0.83 | 1.06 | 1.06 |
| Symmetry imposed | C1 | C1 | C1 |
| Initial particle images (no.) | 3497815 | 3253339 | 2206735 |
| Final particle images (no.) | 462130 | 144646 | 148988 |
| Map resolution (Å) | 2.87 | 2.94 | 3.16 |
| FSC threshold | 0.143 | 0.143 | 0.143 |
| Map resolution range (Å) | | | |
| **Refinement** | | | |
| Initial model used (PDB code) | AlphaFold | AlphaFold | AlphaFold |
| Model resolution (Å) | 2.8 | 2.9 | 3.1 |
| FSC threshold | 0.143 | 0.143 | 0.143 |
| Map sharpening B factor ($Å^2$) | 117.6 | 102.2 | 98.5 |
| Model composition | | | |
| Non-hydrogen atoms | 12070 | 11863 | 12139 |
| Protein residues | 1472 | 1441 | 1479 |
| Ligands | 0 | 1 | 1 |
| B factors (Å2) | | | |
| Protein | 53.10 | 63.00 | 77.18 |
| Ligand | | 79.48 | 103.84 |
| R.m.s. deviations | | | |
| Bond lengths (Å) | 0.005 | 0.004 | 0.006 |
| Bond angles (°) | 0.594 | 0.565 | 0.833 |
| **Validation** | | | |
| MolProbity score | 1.39 | 1.41 | 1.75 |
| Clashscore | 4.93 | 6. 27 | 8.24 |
| Poor rotamers (%) | 0.90 | 0 | 0 |
| Ramachandran plot | | | |
| Favored (%) | 97.33 | 97.69 | 95.64 |
| Allowed (%) | 2.67 | 2.31 | 4.36 |
| Disallowed (%) | 0 | 0 | |
